# Predictable fold retention reveals biophysical constraints on protein evolution across 332 yeast species

**DOI:** 10.64898/2026.12.24.776557

**Authors:** Chen Tian, Gengrong Gao, Tong Wang, Guangming Xiang, Yifan Zhu, Hairong Cheng, Xinqing Zhao, Jens Nielsen, Hongzhong Lu

## Abstract

Sequence divergence obscures remote protein relationships, but how well sequence-defined families capture structural diversity across yeast evolution remains poorly understood. We built a structure-aware comparative genomic framework spanning 332 yeast species and predicted structures for nearly two million proteins. Structure-based clustering reconnected sequence-defined singletons or remote homologues, and resolved structural subgroups within sequence-based gene families. By modelling sequence and structural evolution against relative phylogenetic distance, we uncover a pervasive decoupling: pairs with high sequence identity decline exponentially while the underlying folds are retained. To capture this decoupling, we introduce sequence-adjusted fold retention (SAFR), the cross-species median residual of TM-score after adjustment for sequence divergence, revealing differences missed by absolute structural comparison. Notably, a machine learning model demonstrated that SAFR could be predicted by nine protein attributes (*R*² = 0.63), including residue packing and contact organization, therefore displaying that the intrinsic biophysical architecture could shape fold retention. We further found that low-SAFR proteins were concentrated in macromolecular binding and transcriptional regulation, whereas high-SAFR proteins in catalysis and transmembrane transport, establishing the link between SAFR and the distinct functions of proteins. Finally, leveraging this structural resource we identified 33,251 candidate transcriptional regulators. Deletion of Uga3-like candidate genes in two divergent yeasts supported their involvement in γ-aminobutyric acid (GABA) utilization, revealing species-specific phenotypic divergence. Together, our cross-lineage structural landscape demonstrates how biophysical constraints shape protein fold retention and provides a powerful framework for genome-wide functional discovery across diverse lineages.

## Introduction

Yeasts encompass model organisms, industrial species, pathogenic lineages and numerous poorly characterized lineages, and span broad evolutionary and ecological diversity. Large comparative genomic studies have uncovered extensive variation in genome organization, metabolism, ecological adaptation and phenotype across yeasts^1–3^. This diversity provides a rich genomic resource for studying eukaryal microbial evolution and for discovering useful functions in non-model species^4^. However, the difficulty of recognizing homologous proteins and inferring their functions across deeply diverged lineages remains a major obstacle to exploiting these genomic resources.

Protein families and functional annotations in yeasts are commonly inferred from sequence similarity, conserved domains and sequence-based orthology clustering^5,6^. These approaches perform well among closely related species, but sequence signals decrease over long evolutionary timescales. When sequence identity falls into the twilight zone (approximately 20–35%), sequence-based homology inference becomes substantially less reliable^7^. Remote homologues can consequently be assigned to different orthogroups (OGs) or classified as orphan proteins. Conversely, sequence-defined orthogroups can be structurally and functionally heterogeneous owing to gene duplication, changes in domain architecture and shifts in selective pressure^8–10^. Therefore, the urgent need for current comparative genomics is to address two related problems—reconnecting remote relationships fragmented by sequence divergence and resolving heterogeneity within existing protein families.

Three-dimensional protein structures provide a complementary perspective. Protein folds are often retained after substantial sequence divergence and can therefore provide information to infer the deep evolutionary relationships^11^. Recent methods such as AlphaFold and ESMFold have greatly expanded structural coverage^12,13^ at proteome scale for numerous species. Fast search tools like Foldseek now also enable structure comparisons at large scale^14^. Nevertheless, whether structural comparisons can recover remote homologues, resolve structural heterogeneity within sequence-defined orthogroups and improve functional inference in yeasts has not been systematically assessed.

Here we present a structure-aware comparative genomic framework across 332 yeast species and 11 fungal outgroups. First, we predicted structures for nearly two million proteins to build a comprehensive structural atlas spanning the major yeast lineages. Comparing structure-based clusters with sequence-defined orthogroups allowed us to test whether structural similarity recovers distant homologues split by sequence alone and resolves hidden structural subgroups within sequence-defined families, while case studies of representative families linked structural divergence to functional differentiation. Across homologues spanning broad evolutionary distances, we further characterized how sequence and structural similarity decay with divergence, and introduced a sequence-adjusted fold retention (SAFR) metric to capture structural conservation beyond sequence expectations. We then linked SAFR to protein features and functional categories, evaluated how well these attributes predict cross-species fold retention and structural similarity, and used structural comparison to prioritize candidate transcriptional regulators for experimental validation. Together, by integrating large-scale structural comparisons, predictive modelling and experiments, this work shows how structure-informed analyses clarify fold and functional evolution across yeasts.

## Results

### A structural proteome atlas comprising nearly two million fungal proteins

To address the limitations of sequence-only approaches for detecting remote homology, we developed a high-throughput structural proteomics workflow (Fig. 1a). We obtained 2,012,541 protein sequences from a published dataset comprising 332 yeast species and 11 fungal outgroups^1^. After excluding 16,700 sequences longer than 2,000 amino acids, 1,995,841 sequences were retained for ESMFold structure prediction. Of these structures, 1,124,360 (56.34%) had a mean predicted local distance difference test (pLDDT) score of at least 70 (Fig. 1b). The resulting structures were used for downstream clustering and comparative analyses.

**Fig. 1:**
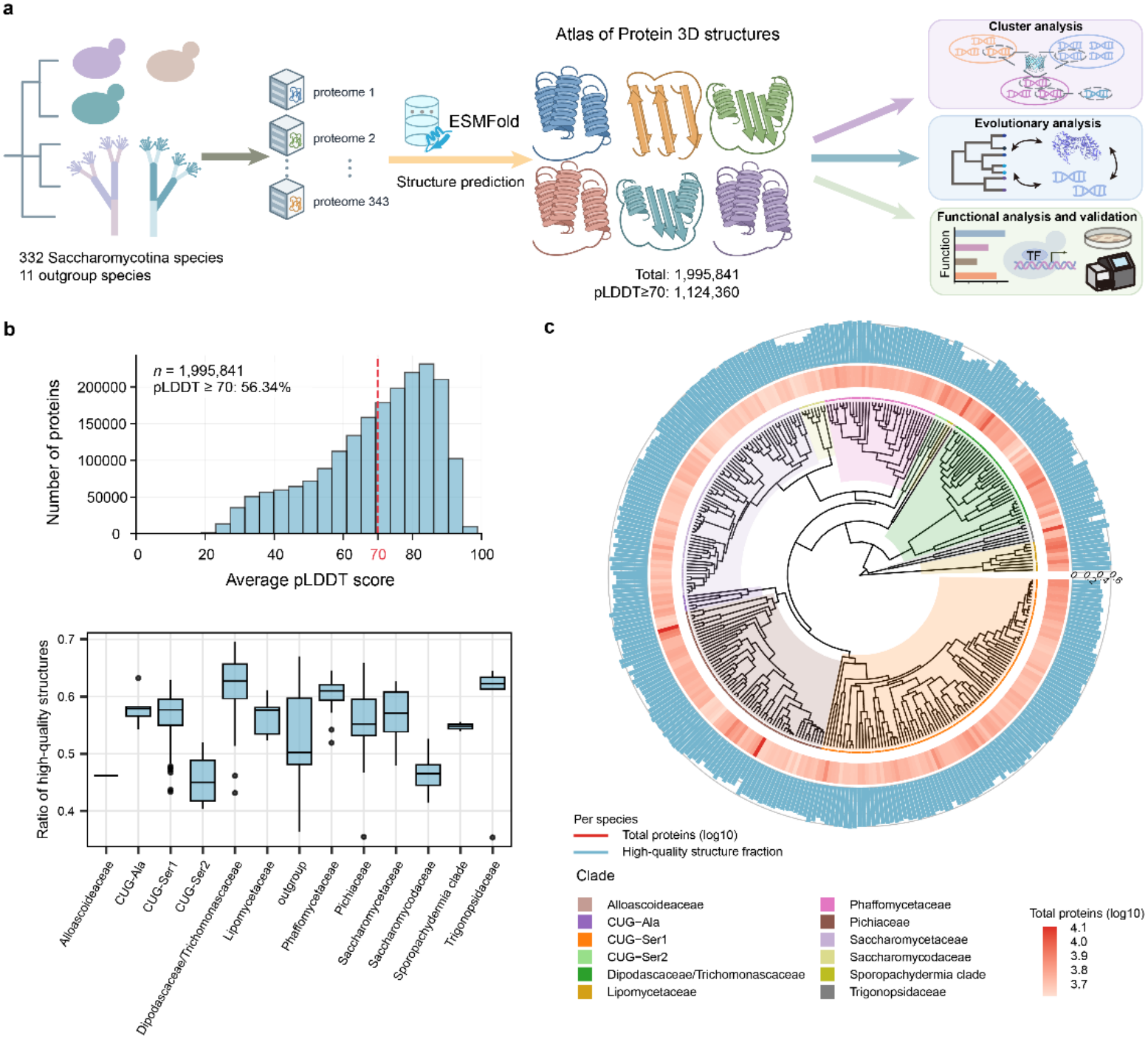
A protein structure atlas spanning 343 fungal species. **a,** Overview of protein structure prediction and downstream clustering, evolutionary and functional analyses across 332 Saccharomycotina species and 11 outgroups. **b,** Distribution of mean pLDDT across all 1,995,841 predicted structures (top), and species-level fractions of high-confidence structures grouped by major lineage (bottom). High confidence is defined as mean pLDDT ≥ 70 and includes 1,124,360 structures (56.34%). **c,** Phylogenetic distribution of protein counts and high-confidence structure fractions. Tree shading denotes major lineages; the red ring shows log₁₀ protein counts, and outer blue bars show high-confidence structure fractions.

To assess whether ESMFold was suitable for fungal proteome-scale modelling, we compared structures predicted by ESMFold with the corresponding ones from AlphaFold2 for *Saccharomyces cerevisiae* and *Schizosaccharomyces pombe* (Supplementary Fig. 1a–f). Mean pLDDT scores from the two methods were positively correlated in both species (Spearman’s ρ = 0.74 and 0.76, respectively; both *P* < 1.0 × 10^−300^). Meanwhile, structural alignment showed that 68.2% (*S. cerevisiae*) and 73.2% (*S. pombe*) of paired structures simulated by two procedures had a TM-score of at least 0.5, indicating that the overall fold was similar between ESMFold and AlphaFold2 predictions for most proteins. Although some structures predicted by AlphaFold2 were assigned higher pLDDT scores, ESMFold was more efficient than AlphaFold2, and thus it could be a practical option for large-scale structural modelling of hundreds of species used in this study.

We next examined whether structure quality was evenly distributed across the yeast phylogeny. The proportion of high-confidence structures was mapped onto the phylogeny of 332 yeast species (Fig. 1c). Median proportions differed among major lineages, including Saccharomycetaceae and CUG-Ser2, but most lineages contained 45–65% high-confidence structures. Thus, the atlas did not show a pronounced taxonomic bias in structure quality that would preclude broad cross-lineage comparisons.

### Structural comparisons expose systematic limitations of sequence-defined protein families

Using the OrthoMCL orthogroups reported in the published comparative genomic dataset of 343 fungal species^1^, we first stratified proteins by orthogroup size to assess the suitability of sequence-defined families for structural analysis. Compared with proteins in small orthogroups (< 10 members), proteins in orthogroups with at least 10 members were much more likely to have high-confidence structures (mean pLDDT ≥ 70: 16.2% versus 64.4%) and sequences of at least 200 amino acids (46.6% versus 85.6%; Fig. 2a). Threshold analysis showed that an orthogroup-size cut-off of 10 retained 83.2% of all proteins and 95.2% of high-confidence structures, while 64.4% of the retained proteins had a mean pLDDT of at least 70 (Supplementary Fig. 2a, b). We therefore used orthogroups with at least 10 members for subsequent orthogroup-level structural analyses. Structure-based clustering of the 1,124,360 models with mean pLDDT ≥ 70 yielded 46,103 clusters using Foldseek^14^. Applying an additional minimum sequence-identity threshold of 0.3, while retaining the same structural matching parameters, increased the number of clusters to 89,671 (Fig. 2b and Supplementary Fig. 2c), suggesting that sequence-based clustering can underestimate structural continuity among remote homologues.

**Fig. 2:**
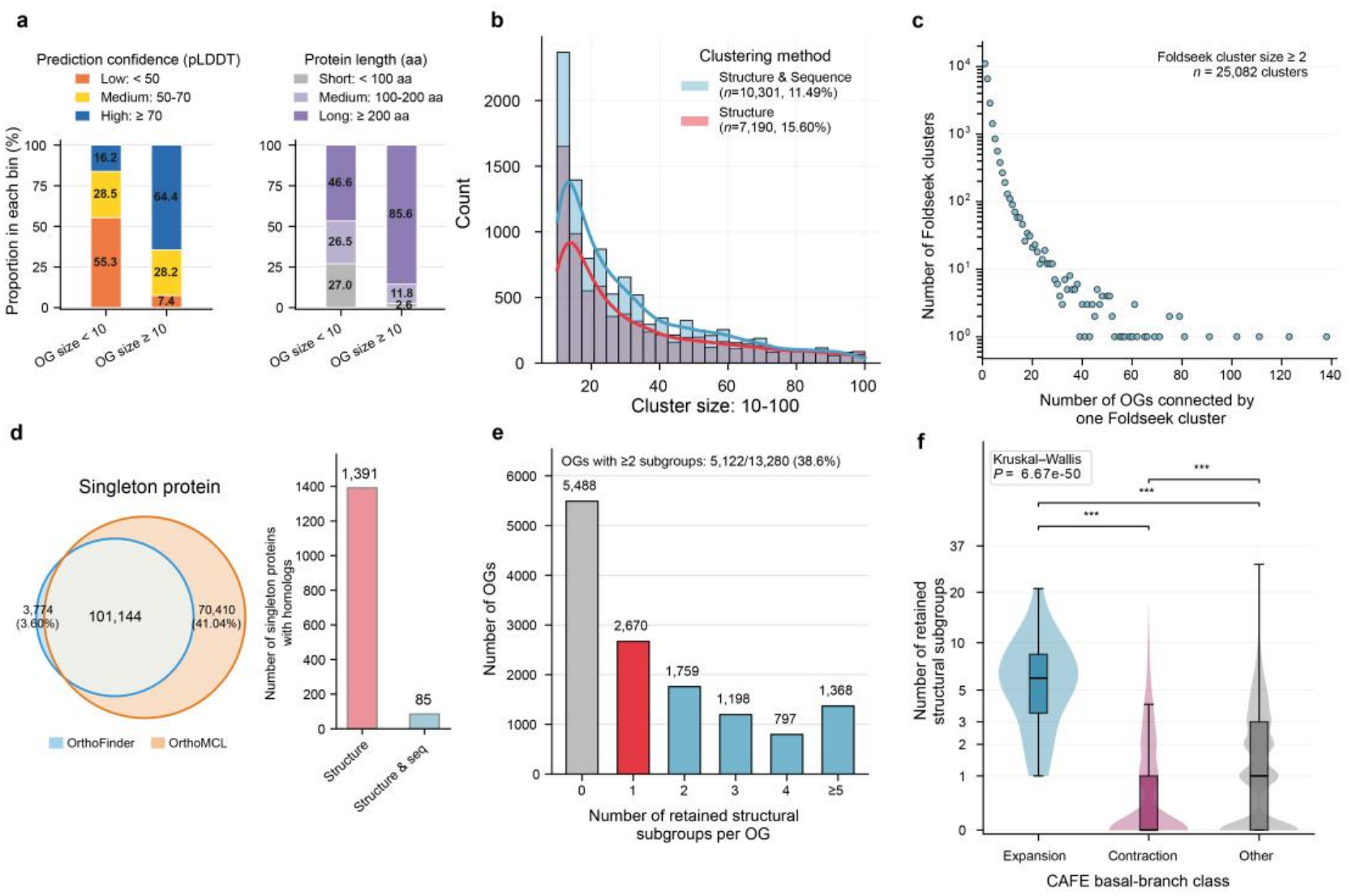
Structural clustering reveals diversity within and relationships between orthogroups. **a,** Prediction-confidence and protein-length composition of small orthogroups (OGs; < 10 genes) and large OGs (≥ 10 genes). **b,** Size distributions of clusters containing 10–100 proteins under structural or combined structural and sequence criteria. Legends indicate cluster counts and their fractions among all clusters. **c,** Distribution of the number of OGs represented in Foldseek clusters containing at least two proteins. **d,** Overlap of singleton assignments by OrthoFinder and OrthoMCL (left), and numbers of shared singletons assigned to multi-protein Foldseek clusters under the two clustering criteria (right). **e,** Distribution of retained structural subgroup numbers across 13,280 OGs. Subgroups represented by at least three members within an OG were retained; 5,122 OGs contain at least two subgroups. **f,** Comparison of retained structural subgroup numbers among OGs assigned to CAFE expansion, contraction and other categories. The global Kruskal–Wallis test result is indicated. Three asterisks indicate Bonferroni-adjusted *P* < 0.001 from two-sided Mann–Whitney *U* tests.

We then compared the Foldseek clusters with orthogroups. To exclude clusters that contained no pairwise structural relationship, we considered only the 25,082 Foldseek clusters with at least two members. Most structural clusters encompassed a few sequence-based orthogroups, but a small subset linked tens or more than 100 sequence-defined subgroups together (Fig. 2c), indicating that proteins assigned to different orthogroups based on sequence comparison can retain a common underlying fold. The structural reconnection of sequence-defined singletons provided further evidence for this pattern. OrthoMCL and OrthoFinder jointly classified 101,144 proteins as singletons, of which only 4,532 (4.48%) had mean pLDDT ≥ 70 (Supplementary Fig. 2d). Among these high-confidence singletons, 1,391 (30.69%) clustered structurally with at least one other protein. Only 85 of the 4,532 high-confidence singletons retained such structural partners when a minimum sequence identity of 30% was imposed (Fig. 2d). Some proteins classified as singletons by sequence-based methods may therefore represent highly diverged homologues that retain detectable structural similarity.

Structural comparisons also revealed heterogeneity within sequence-defined orthogroups. For orthogroups with at least 10 members, we counted a Foldseek cluster as a retained structural subgroup only when it contained at least three members of that orthogroup. Although this requirement excluded weakly supported singleton and doubleton subgroups, approximately 96.5% of mapped proteins were retained (Supplementary Fig. 2e). Of 13,280 eligible orthogroups, 5,122 (38.6%) contained at least two retained structural subgroups and 1,368 contained five or more (Fig. 2e and Supplementary Fig. 2f). Thus, many sequence-defined orthogroups have diverged into distinguishable structural subgroups, pointing to hidden functional diversification within seemingly unified sequence families.

To probe the structural heterogeneity across gene-family evolution, we mapped OrthoMCL orthogroups onto previously published CAFE expansion–contraction classifications for 332 yeast species^15^ and compared the number of structural subgroups among families with different evolutionary states. Expanded families contained significantly more structural subgroups (Fig. 2f) and orthogroup size was also positively correlated with the number of subgroups (Spearman’s ρ = 0.59, *P* < 1 × 10^−300^; Supplementary Fig. 2g). Because subgroup number was an overdispersed count variable with many zeros, we modelled this relationship using negative binomial (NB2) regression with a log link. The fitted relationship was E(*Y*|*x*) = 0.081*x*^0.658^, where *x* is orthogroup size and E(*Y*|*x*) is the expected number of structural subgroups; consequently, doubling orthogroup size corresponded to an approximately 1.58-fold increase in expected subgroup count. This sublinear scaling indicates that larger gene families harbour more structural subgroups, yet most additional paralogues or members retain existing folds rather than adopting novel ones.

### Structural subgroups resolve potential functional divergence within the OG3630 glutathione transferase family

To examine structural heterogeneity within a single sequence-defined family in detail, we selected OG3630 as an illustrative case. This orthogroup comprises 307 proteins across 226 species and includes a single member from *S. cerevisiae*, the glutathione transferase Gtt1 (YIR038C). Notably, despite low pairwise sequence identity (median 32.0%), family members retained a highly conserved overall fold (median pairwise TM-score 0.876) and were predicted with high confidence (99.3% of structures with mean pLDDT ≥ 70; Fig. 3a). Pairwise TM-scores were also highly consistent between structures simulated by ESMFold and AlphaFold2 (Spearman’s ρ = 0.93 across all pairs; ρ = 0.94 for pairs involving YIR038C; Fig. 3b and Supplementary Fig. 3a), indicating that the structural signal is robust to the prediction method. We performed cluster analysis of proteins from OG3630 based on structure comparison using Foldseek^14^ and found that these proteins could be divided into several groups, including a dominant module made up of 257 proteins (primarily foldseek_9118, *n* = 255, containing YIR038C, along with foldseek_30715) and two smaller, isolated subgroups, foldseek_21147 (*n* = 37) and foldseek_39637 (*n* = 10; Fig. 3c). Structural superpositions showed that both minor subgroups preserved the glutathione-transferase core fold while carrying additional structural elements outside this core (Fig. 3c). In Geometricus shape-descriptor space, the three subgroups occupied distinct regions for both ESMFold and AlphaFold2 structures and did not cluster by phylogenetic lineage (Fig. 3d and Supplementary Fig. 3b,c), indicating that this partition reflects genuine structural divergence rather than species origin or prediction method.

**Fig. 3:**
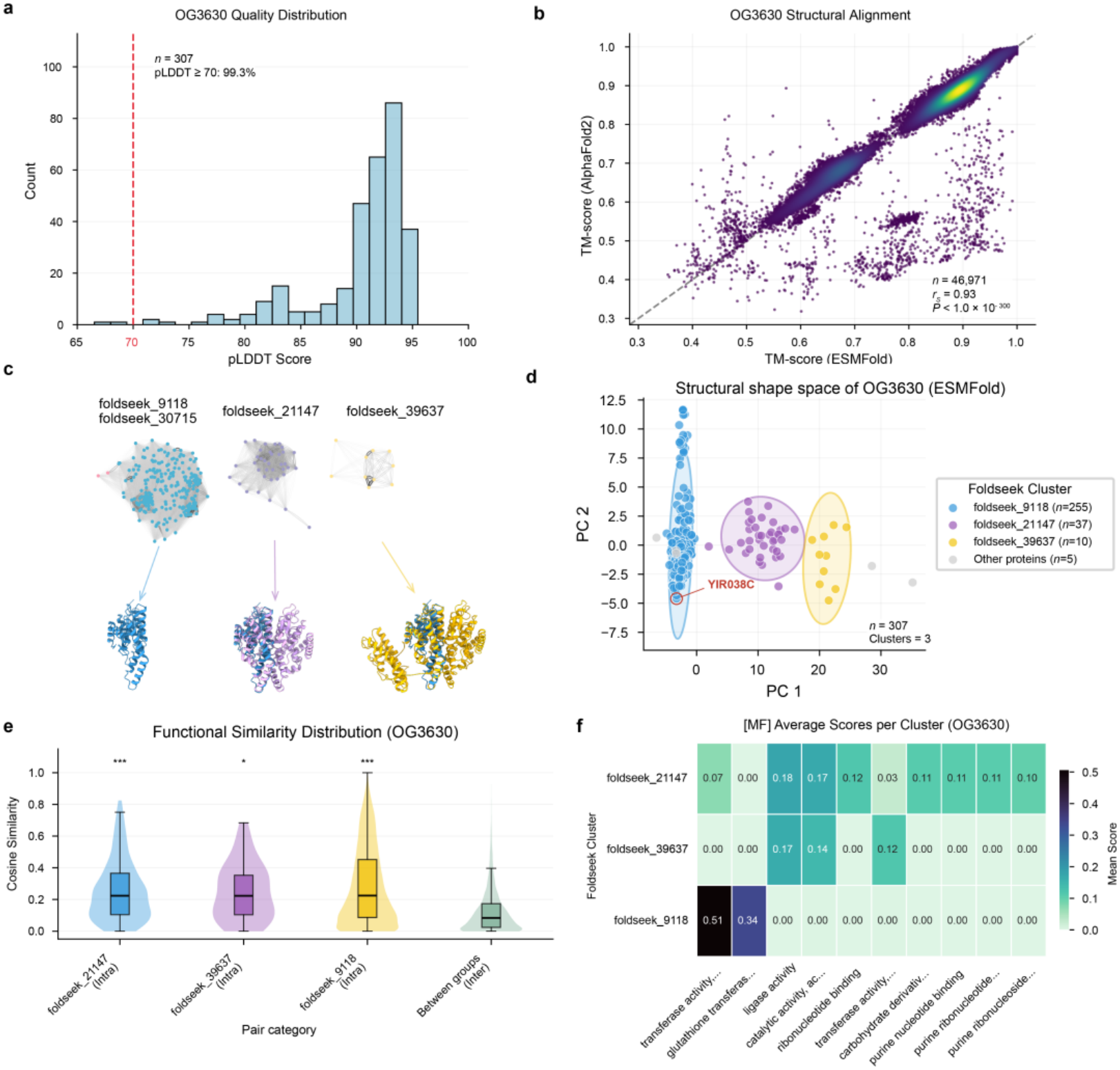
Structural and functional diversity within OG3630. **a,** Distribution of mean pLDDT for 307 proteins in OG3630. The dashed line marks the high-confidence threshold of 70. **b,** Comparison of pairwise TM-scores from ESMFold and AlphaFold2 structures for all 46,971 non-redundant protein pairs in OG3630. Colours indicate point density; the dashed line denotes equal TM-scores. **c,** Structural similarity networks and representative structural superpositions of OG3630 proteins. Nodes represent proteins, coloured by Foldseek cluster assignment. **d,** Principal component analysis of Geometricus structural features. Each point represents a protein, coloured by Foldseek cluster assignment. The *Saccharomyces cerevisiae* reference protein YIR038C is highlighted. **e,** Distributions of cosine similarity between DeepFRI functional vectors for within-cluster and between-cluster protein pairs. Asterisks indicate one-sided tests using 9,999 permutations of protein cluster labels while preserving cluster sizes, with Benjamini–Hochberg (BH) correction within the OG: *, adjusted *P* < 0.05; ***, adjusted *P* < 0.001. **f,** Mean DeepFRI prediction scores for selected GO molecular-function terms within each Foldseek cluster. Colours and cell values indicate cluster means.

We next asked whether these structural subgroups correspond to distinct functions by comparing their functional profiles based on the prediction by a deep-learning model DeepFRI^16^. Mean cosine similarity between DeepFRI functional vectors was significantly higher within each Foldseek subgroup than between subgroups (Fig. 3e and Supplementary Fig. 3d), indicating that the structural partition is accompanied by differences in predicted function. At the level of individual Gene Ontology (GO) molecular function (MF) terms, the largest cluster (foldseek_9118), which contains the experimentally characterized glutathione transferase Gtt1/YIR038C, showed strong, concentrated predictions for glutathione transferase and related transferase activities, consistent with the canonical function of the family (Fig. 3f). By contrast, the two minor subgroups (foldseek_21147 and foldseek_39637) showed markedly weaker glutathione transferase signals and relatively higher scores for alternative terms such as ligase activity and catalytic activity acting on a protein (Fig. 3f and Supplementary Fig. 3e). Together, these results indicate that the structurally distinct clusters within this sequence-defined orthogroup are associated with different predicted functional profiles.

### Proteome-wide structural conservation reveals deep constraints among remote yeast homologues

To examine how sequence divergence and structural conservation covary across yeast evolution, we compared *S. cerevisiae* proteins with their homologs in several other yeast species selected, based on the phylogeny, to span a wide range of evolutionary distances. Three representative species pairs were used to illustrate short, intermediate, and long evolutionary distances (Fig. 4a–c). As the relative evolutionary distance increased, the distribution of pairwise sequence identity shifted markedly toward lower values: the proportion of pairs with ≥ 70% sequence identity fell from 93.5% in the closest comparison to 7.0% in the most distant, whereas the proportion below 30% identity rose from 0.3% to 18.3%. In contrast, TM-scores remained high for a large fraction of the most divergent pairs, and sequence identity and structural similarity were therefore only moderately correlated in each of the three comparisons (Spearman’s ρ = 0.47–0.51). Together, these results indicate that three-dimensional folds are frequently retained even after extensive sequence divergence.

**Fig. 4:**
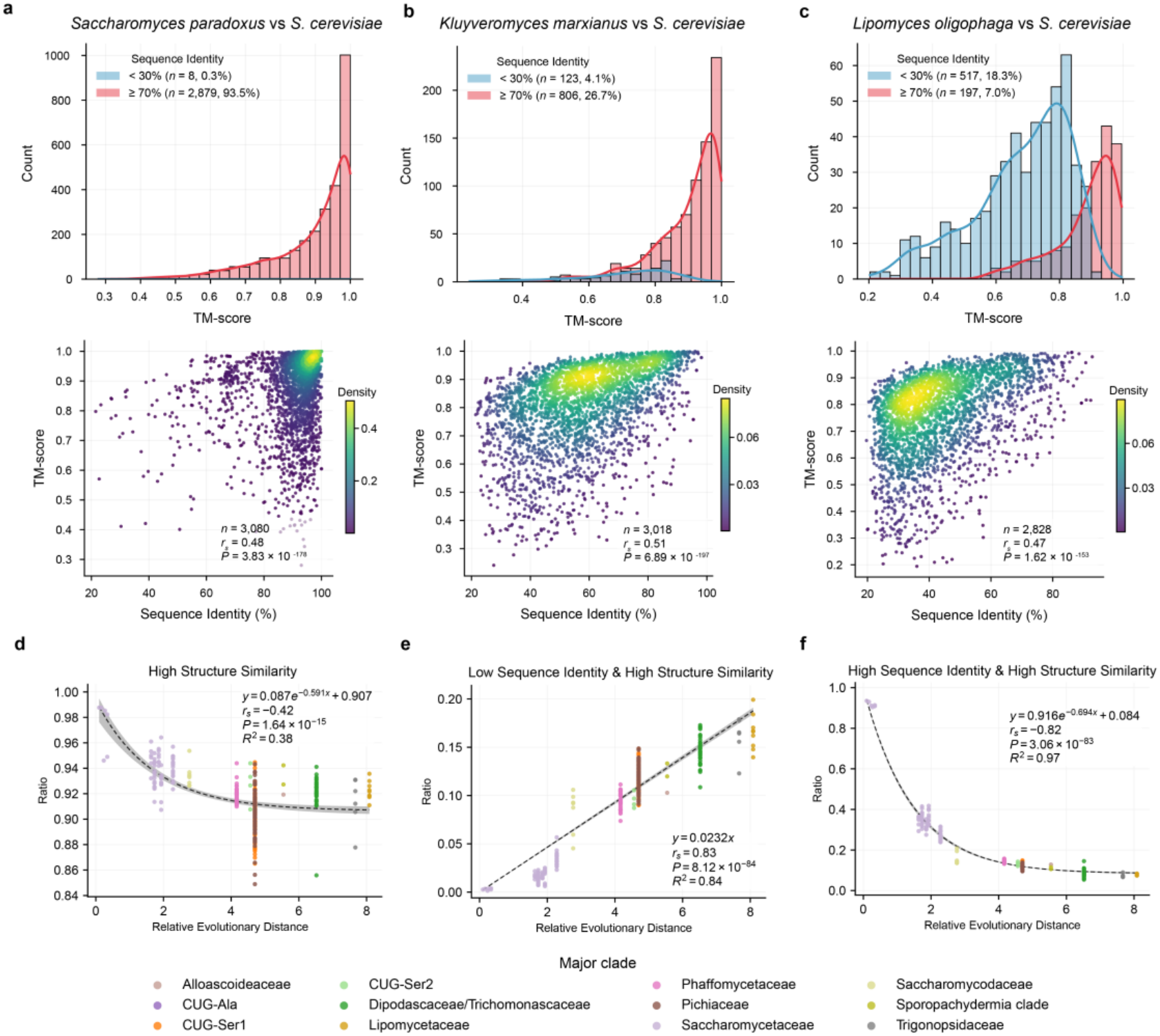
Sequence and structural conservation across yeast lineages. **a–c,** Sequence and structural comparisons of *Saccharomyces cerevisiae* with *Saccharomyces paradoxus* (**a**), *Kluyveromyces marxianus* (**b**) and *Lipomyces oligophaga* (**c**). Top, TM-score distributions for protein pairs with low and high sequence identity. Bottom, sequence identity versus TM-score for all valid pairs, coloured by point density. **d,** Proportion of all valid protein pairs with high structural similarity as a function of relative evolutionary distance. **e,f,** Proportions of low-sequence-identity (**e**) and high-sequence-identity (**f**) pairs among structurally similar protein pairs as a function of relative evolutionary distance. Analyses included only pairs for which both structures had mean pLDDT ≥ 70. High structural similarity was defined as TM-score ≥ 0.5; low and high sequence identity were defined as < 30% and ≥ 70%, respectively. In d–f, each point represents a target species, coloured by major lineage. Dashed lines show constrained exponential fits (**d,f**) or a constrained linear fit (**e**). Shading indicates pointwise 95% bootstrap confidence intervals for the fitted mean. Spearman correlations and two-sided *P* values are indicated.

To extend these observations beyond three representative comparisons, we quantified the same trends across 331 yeast species ordered by increasing evolutionary distance from *S. cerevisiae*. Across all valid protein pairs, the fraction with high structural similarity declined only modestly, from approximately 99% at the shortest distances to approximately 91% at the far end of the sampled range (*y* = 0.087 × e^−0.591*x*^ + 0.907; Spearman’s ρ = −0.42, *R*² = 0.38; Fig. 4d). The more pronounced change occurred within the structurally similar pairs: the fraction with sequence identity below 30% increased by approximately 2.32 percentage points per unit of relative evolutionary distance (*y* = 0.0232*x*; ρ = 0.83, *R*² = 0.84; Fig. 4e), reaching a fitted value of approximately 18.8% in the most distant species. Conversely, the fraction with sequence identity of at least 70% declined steeply at shorter distances and approached 9% at the distant end of the sampled range (*y* = 0.916 × e^−0.694*x*^ + 0.084; ρ = −0.82, *R*² = 0.97; Fig. 4f). Thus, across the sampled species, structural similarity is largely retained while sequence identity decreases with increasing relative evolutionary distance. These fitted relationships provide a quantitative basis for evaluating how far structure-based comparisons can be extended beyond the high-sequence-identity regime.

### Protein attributes explain and predict variation in cross-species structural conservation

Having found that sequence and structural conservation are not fully coupled at the proteome level, we next asked which protein attributes are associated with this difference. Using *S. cerevisiae* proteins as queries, we identified the best structural match for each query across 331 other yeast species. After quality filtering, the final dataset comprised 899,159 matches covering 3,233 query proteins. To distinguish overall structural similarity from additional structural retention beyond that expected from sequence divergence, we calculated the median cross-species TM-score as an absolute measure of fold conservation, together with a newly defined metric, sequence-adjusted fold retention (SAFR, Methods), which quantifies the residual structural similarity relative to the proteome-wide expectation at the same level of sequence divergence. Positive SAFR values therefore indicate greater structural similarity than expected for a given degree of sequence divergence (Fig. 5a).

**Fig. 5:**
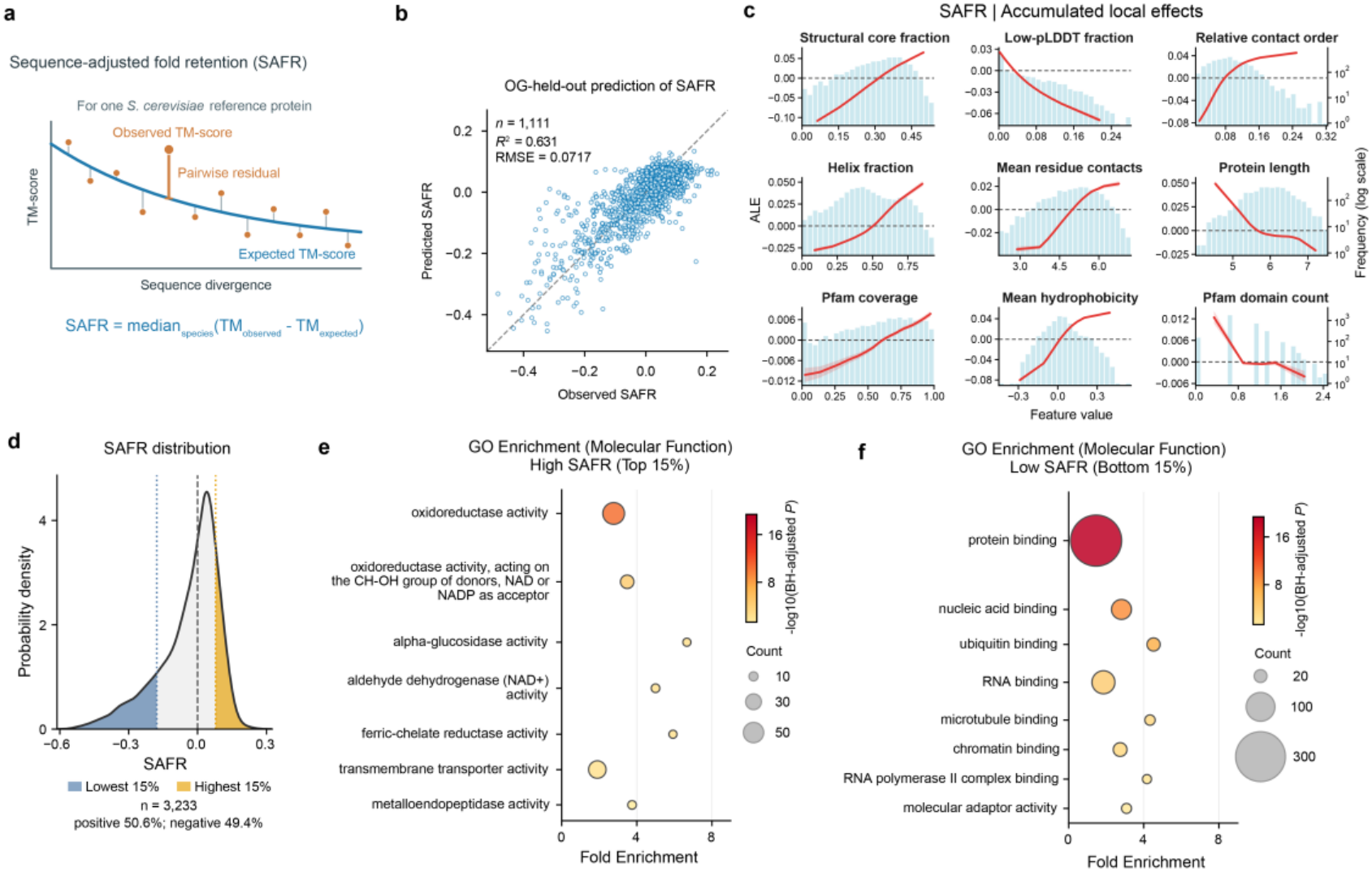
Protein attributes predict variation in cross-species structural conservation. **a,** Schematic definition of the sequence-adjusted fold retention (SAFR). For each reference protein, SAFR is the cross-species median of the residuals between observed TM-scores and their out-of-fold predictions given sequence divergence. **b,** Prediction of SAFR for 1,111 proteins in the OG-held-out test set using the nine-attribute neural network model. Predictions are averaged across five networks trained with different seeds; the dashed line denotes equal predicted and observed values. **c,** First-order accumulated local effects (ALE) of the nine selected attributes on predictions from the frozen SAFR neural network ensemble, calculated for 3,233 query proteins with complete inputs. Red lines represent centred ALE responses, and shaded regions indicate pointwise 95% confidence intervals obtained by OG-cluster bootstrap. Light-blue histograms show the distributions of attribute values, with frequencies displayed on a logarithmic secondary axis. Horizontal dashed lines indicate ALE = 0. **d,** Distribution of SAFR across all 3,233 query proteins. Blue and yellow shading mark the bottom and top 15%, respectively. Coloured vertical lines indicate the corresponding percentile thresholds; the grey line marks SAFR = 0. **e,f,** GO molecular function enrichment among proteins in the top (**e**) and bottom (**f**) 15% of SAFR, using all 3,233 query proteins as the background. Bubble size indicates gene count, and colour indicates −log₁₀(BH-adjusted *P*). Only terms with BH-adjusted *P* < 0.05 are shown.

Using stochastic-gate feature selection^17^ and orthogroup-grouped neural networks trained on 24 candidate attributes (Methods), we identified a nine-attribute model for SAFR and a ten-attribute model for median cross-species TM-score. On held-out test sets, the SAFR model achieved *R*² = 0.631 across 1,111 proteins (RMSE = 0.0717; Fig. 5b), and the TM-score model achieved *R*² = 0.595 across 1,028 proteins (RMSE = 0.0980; Supplementary Fig. 4b). Accumulated local effects (ALE) analysis^18^ showed that, in both models, predictions increased with structural core fraction, relative contact order, helix fraction and mean residue contacts, and decreased with protein length and low-pLDDT fraction (SAFR, *n* = 3,233, Fig. 5c; TM-score, *n* = 2,972, Supplementary Fig. 4a). Jointly ablating structural core fraction, relative contact order and mean residue contacts reduced the cross-validated *R*² of the SAFR model from 0.659 to 0.471. Together, these results link fold retention to residue packing and contact organization, consistent with stronger evolutionary constraints at buried sites^19^. Beyond these shared structural features, the mean hydrophobicity and Pfam domain count could contribute to the prediction of SAFR, whereas the within-species *d*N/*d*S, protein abundance and predicted disorder fraction could influence the prediction of median cross-species TM-score. In the latter, ALE curves showed that the predicted values decreased with predicted disorder fraction and increased with protein abundance, consistent with slower sequence evolution of highly expressed proteins^20^.

Of the 3,233 query proteins, 50.6% were SAFR-positive and 49.4% were SAFR-negative (Fig. 5d). In GO molecular-function enrichment analysis (BH-adjusted *P* < 0.05), the top 15% of proteins ranked by SAFR were enriched for catalytic and transport activities, including oxidoreductase, α-glucosidase, ferric-chelate reductase and transmembrane transporter activities (Fig. 5e). By contrast, the bottom 15% were enriched for macromolecular binding, notably protein, nucleic acid, chromatin, ubiquitin and RNA polymerase II complex binding, together with molecular adaptor activity (Fig. 5f). When proteins were grouped by sequence identity and structural conservation without adjustment for sequence divergence, proteins with both high sequence identity and high TM-score were enriched for structural constituent of ribosome, nucleotide binding (ATP, GTP and NAD) and protein-folding chaperone activities (Supplementary Fig. 4e), whereas proteins with low sequence identity but high TM-score were enriched for ferric-chelate reductase activities and RNA polymerase II-specific DNA-binding transcription factor activity (Supplementary Fig. 4f). Thus, whereas high absolute structural similarity can reflect slow sequence evolution, SAFR separates catalytic enzymes and transmembrane transporters with strong fold retention from binding and transcription-related proteins with weaker fold retention.

To determine whether SAFR captures information not already contained in sequence identity or median cross-species TM-score, we compared predefined functional categories with all remaining proteins in the 3,233-protein background (BH-adjusted *P* < 0.05; Supplementary Fig. 4c,d). Ribosomal proteins had higher sequence identity and TM-score than the background but did not differ significantly in SAFR, indicating that their structural conservation is largely accounted for by slow sequence evolution rather than by excess fold retention. Enzymes of glycolysis/gluconeogenesis and the pentose phosphate pathway exceeded the background across all three metrics, whereas basal transcription factors had lower TM-score and SAFR. Transporters as a whole showed elevated TM-score and SAFR without a corresponding increase in sequence identity. Within this group, pores and ion channels exhibited lower sequence identity alongside higher SAFR, consistent with conserved transmembrane pore folds^21,22^, whereas SLC25 mitochondrial carriers scored higher across all three metrics, consistent with their conserved transport fold^23^.

### Structural similarity expands the search space for candidate transcriptional regulators

The enrichment of DNA-binding transcription factor activity among proteins with low sequence identity but high structural similarity (Supplementary Fig. 4f) raised the question of how widespread this pattern is among transcription factors (TFs) and whether it could facilitate the identification of candidate transcriptional regulators. Starting from a manually curated set of known transcription factors compiled in this study, we combined the homolog proteins identified by Foldseek and US-align across the sampled yeast and fungal proteomes. Many retained homolog protein pairs had low sequence identity but high structural similarity. Among 50,986 pairs with TM-score ≥ 0.5, 39,061 (76.6%) had sequence identity below 30%, whereas only 11,925 (23.4%) had identity of at least 30% (Fig. 6a). Structure-based annotation therefore helps to recover those candidate homolog relationships that may be difficult to detect using sequence-based searches.

**Fig. 6:**
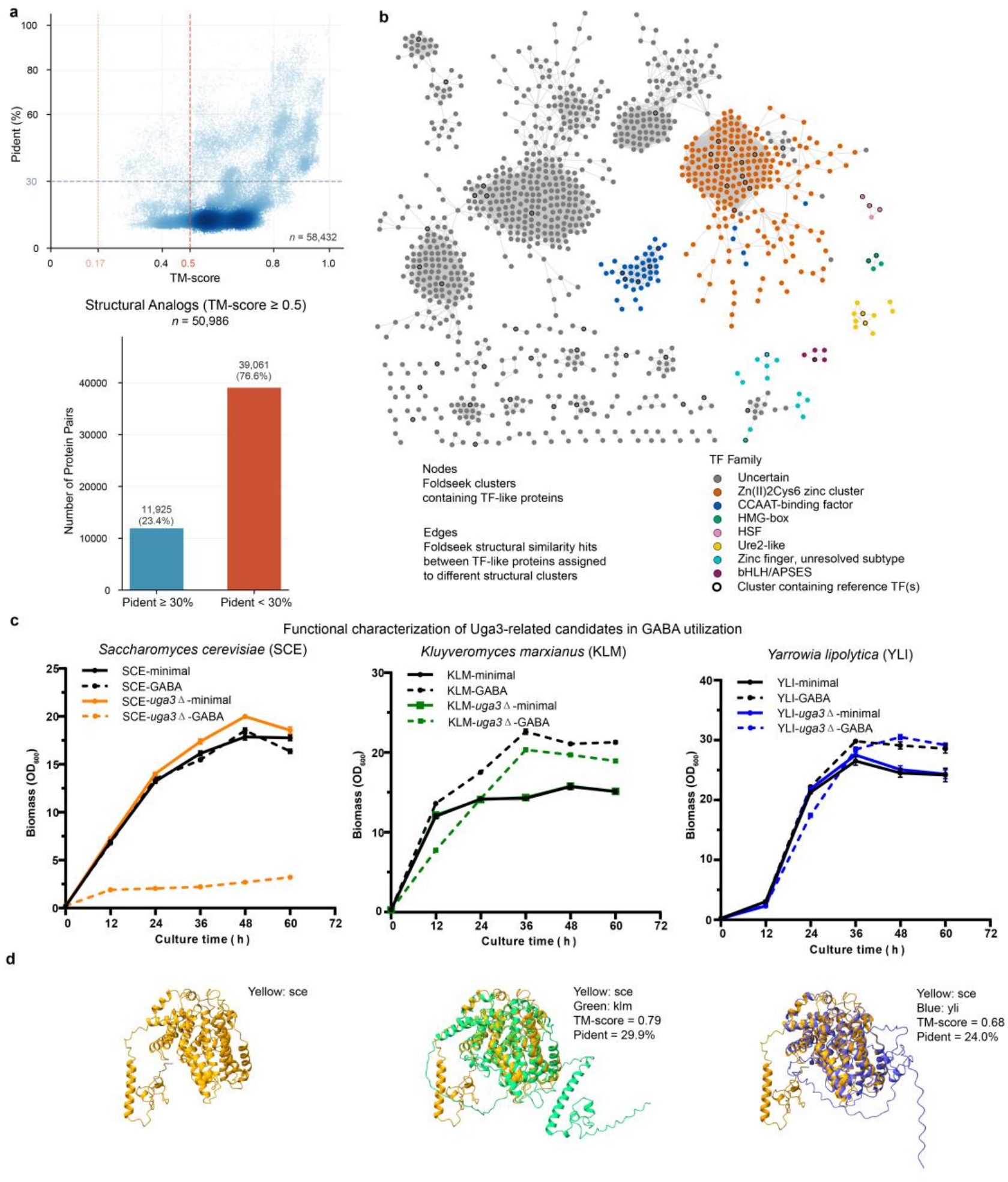
Structure-guided identification and functional validation of yeast transcription factors. **a,** Sequence identity versus TM-score for transcription factor (TF)-associated protein pairs (top), and the proportions with sequence identity ≥ 30% or < 30% among pairs with TM-score ≥ 0.5 (bottom). **b,** Network of structural clusters containing TF-like proteins. Only clusters with at least one intercluster edge are shown. Nodes represent Foldseek clusters, and edges indicate structural similarity hits between proteins in different clusters. Colours denote dominant TF families; black outlines mark clusters containing reference TFs. **c,** Growth of wild-type and corresponding gene-deletion strains of *Saccharomyces cerevisiae*, *Kluyveromyces marxianus* and *Yarrowia lipolytica* in minimal and GABA media. Biomass is measured as OD₆₀₀; solid and dashed lines denote minimal and GABA media, respectively. Data are presented as mean ± s.d. of three independent biological replicates. **d,** Predicted structure of *S. cerevisiae* Uga3 and its superpositions with the corresponding proteins from *K. marxianus* and *Y. lipolytica*. Yellow, green and blue denote the three species, respectively. TM-scores and sequence identities are indicated.

The 50,986 protein pairs comprised 70 reference TFs and 33,251 distinct candidate proteins. These proteins were mapped onto the Foldseek structural network (Fig. 6b). Of the 1,435 structural clusters, 1,035 contained only TF-like proteins labelled Uncertain. Among the remaining 400 clusters, 399 (99.75%) contained only a single annotated TF family. At the protein level, 25,208 candidates (75.8%) were classified as Uncertain based on their best-matching reference TFs. The fungal Zn₂Cys₆ family was the most frequently assigned family, accounting for 5,953 of the remaining 8,043 candidates (74.0%). Consistent with this finding, 10 of the 11 proteins contributing to the enrichment of RNA polymerase II-specific DNA-binding transcription factor activity in the low-sequence-identity group (Supplementary Fig. 4f) were annotated with a Zn₂Cys₆ DNA-binding domain.

To assess the utility of structural similarity screening for identifying transcription factors in distantly related yeasts, we examined Uga3, a member of the Zn₂Cys₆ family that regulates the utilization of γ-aminobutyric acid (GABA) in *S. cerevisiae* (Fig. 6c). Growth on GABA as the sole nitrogen source provided a measurable phenotype for testing candidate gene function. Using the predicted structure of *S. cerevisiae* Uga3 as the query, we searched the structural proteomes of *Kluyveromyces marxianus* and *Yarrowia lipolytica* for Uga3-related candidate proteins. Among structural matches with a mean pLDDT of at least 70, one candidate was selected from each species; both had the highest mean pLDDT and the highest TM-score to *S. cerevisiae* Uga3 among the candidates identified in their respective species. Nevertheless, both candidates shared less than 30% sequence identity with *S. cerevisiae* Uga3, indicating that detectable structural similarity was retained despite substantial sequence divergence (Fig. 6d). We therefore deleted the genes encoding these candidate proteins to test their contributions to GABA-dependent growth.

To evaluate their functional relevance, we compared the growth of wild-type strains and the corresponding gene-deletion strains in liquid minimal medium containing 20 mM GABA in place of ammonium sulfate as the sole nitrogen source. In *S. cerevisiae*, the wild-type strain grew robustly and reached an OD₆₀₀ of 16.36 after 60 h. By contrast, the *uga3Δ* strain showed severely impaired growth throughout the cultivation period, confirming that Uga3 is required for efficient *S. cerevisiae* growth when GABA is the sole nitrogen source. In *K. marxianus*, deletion of the gene encoding the Uga3-related candidate reduced biomass accumulation relative to the wild type, with an approximately 11% lower endpoint OD₆₀₀. In *Y. lipolytica*, the candidate-gene deletion strain and the wild type ultimately reached similar stationary-phase cell densities, but the deletion strain showed a pronounced growth delay during the first 36 h. Its OD₆₀₀ remained lower than that of the wild type during this period before gradually recovering. These deletion phenotypes linked the structurally identified candidates to growth when GABA was the sole nitrogen source, despite their low sequence identity to *S. cerevisiae* Uga3. The effects differed in magnitude and timing among species, suggesting that the candidates contribute differently to GABA-dependent growth. Structural similarity thus guided the identification of functionally relevant candidates, although their contributions to GABA-dependent growth are species dependent.

## Discussion

By integrating predicted protein structures into comparative genomics across deeply diverged yeasts, this study reveals structural relationships that are obscured by sequence-defined orthology and family boundaries. Structure-based clustering both reconnected candidate remote homologues separated by sequence-based methods and resolved multiple structural subgroups within individual sequence-defined orthogroups. These findings highlight two complementary limitations of sequence clustering: rapid sequence divergence fragments remote homologous relationships, whereas broad sequence-based groupings can mask structural diversification within a family. Proteome-wide comparisons across the yeast phylogeny quantify how rapidly sequence similarity decays relative to structure: with increasing evolutionary distance, sequence identity declines steeply while overall structural similarity remains largely intact, in line with earlier studies of structural conservation^24,25^. Selection to maintain fold stability helps explain this pattern: amino acid substitutions can accumulate while a stable fold is retained, whereas evolutionary trajectories toward alternative folds are constrained by unstable intermediates^26^. Thus, structural comparisons provide an additional layer of evidence for detecting remote homology, refining family boundaries and establishing quantitative cross-lineage conservation baselines once sequence signals have weakened.

These cross-lineage baselines capture proteome-wide trends, but at the level of individual proteins, absolute structural similarity conflates slow sequence divergence with fold-level constraint. We therefore introduced SAFR to measure fold retention beyond sequence-based expectations. Our modelling showed that SAFR is closely associated with features describing residue packing and contact organization, consistent with stronger evolutionary constraints on buried cores^19^. Local backbone shifts and compensatory side-chain substitutions can still accommodate sequence variation without disrupting overall architecture^27^. Fold-level constraint also varies with functional demand^28^. Many metabolic enzymes and transmembrane transporters depend on defined spatial geometries and retain their folds despite sequence divergence, whereas macromolecular-binding and transcription-related proteins show weaker sequence-adjusted fold retention. By contrast, the high structural similarity of ribosomal proteins is largely accounted for by their slow sequence evolution rather than by excess fold retention. SAFR thus provides a sequence-adjusted scale for comparing structural constraint across functional classes, and combining it with residue-level contact conservation could help pinpoint structural units that sustain fold stability.

Together, our findings establish fold retention as a predictable, biophysically constrained component of protein evolution that complements sequence-based inference in diverged yeasts. However, large-scale predicted structures primarily represent static, single-chain conformations. They do not fully capture intrinsic disorder, conformational dynamics or the effects of binding partners, ligands and nucleic acids on cellular function^29,30^. Structural similarity therefore provides a basis for investigating functional conservation rather than a direct measure of it. Future comparisons incorporating conformational ensembles and protein complexes could reveal whether conserved folds are accompanied by changes in conformational dynamics or interaction interfaces across yeast species.

## Methods

### Datasets and phylogenetic framework

We used the budding-yeast comparative genomic dataset assembled by Shen et al.^1^. The dataset comprises 332 Saccharomycotina species and 11 fungal outgroups, for a total of 343 species. Genome assemblies and annotations, predicted protein sequences, OrthoMCL orthogroups and the time-calibrated phylogeny were obtained from that study. The corresponding procedures for data generation, orthology inference and phylogenetic analysis are described therein. The original dataset contained 2,012,541 predicted protein sequences. We standardized species names and protein identifiers and retained the classification into 12 major yeast lineages used in the source study.

### Protein structure prediction

To limit the computational requirements of individual prediction jobs, we modelled proteins no longer than 2,000 amino-acid residues. After this filter, 1,995,841 sequences (99.17% of the original dataset) entered the structure-prediction workflow.

To balance computational cost and processing time, protein structures were predicted with ESMFold v2.0.1, which generates three-dimensional models directly from individual amino-acid sequences without multiple-sequence alignment or template searches^13^. Jobs were run on the A100 partition of the Shanghai Jiao Tong University high-performance computing platform, with 16 CPU cores and one NVIDIA A100 40-GB GPU per job. We used the esm.pretrained.esmfold_v1 model with --chunk-size 128, --num-recycles 1 and --max-tokens-per-batch 0.

Model confidence was assessed using the mean predicted local distance difference test (pLDDT) score, which ranges from 0 to 100, with higher values indicating greater local confidence. A mean pLDDT score of at least 70 generally indicates a reliable overall backbone conformation^12^. We therefore used mean pLDDT ≥ 70 to define high-confidence models for downstream analyses.

### Concordance between ESMFold and AlphaFold2 models

We assessed ESMFold models against AlphaFold2 at two levels: the proteomes of *S. cerevisiae* and *S. pombe* and selected representative orthogroups. For the proteome-wide comparison, AlphaFold2 models for *S. cerevisiae* and *S. pombe* were obtained from AlphaFold Protein Structure Database v4^31^, and their pLDDT scores were calculated. Models were matched to the ESMFold predictions by protein identifier, and pLDDT scores from the two methods were compared. For each matched protein, the ESMFold and AlphaFold2 models were aligned with US-align v20220924 using default parameters^32^. The reported TM-score was used to quantify agreement in overall fold.

For representative-family comparisons, members of OG3630 were additionally modelled with ColabFold v1.5.5^33^. Jobs were run on the A100 partition with one NVIDIA A100 40-GB GPU and eight CPU cores. The principal options were --num-recycle 3, --num-models 5, --model-type auto, --templates, --rank plddt, --amber and --use-gpu-relax. For each sequence, we retained the top pLDDT-ranked Amber-relaxed model.

All non-redundant protein pairs within each orthogroup were aligned separately for the ESMFold and AlphaFold2 model sets using US-align with default parameters, producing two TM-score matrices. TM-scores for the same protein pairs were matched between matrices, and concordance was evaluated using Spearman rank correlation. We also compared TM-scores from each annotated *S. cerevisiae* reference protein to the other members of its orthogroup under both prediction methods.

### Proteome-wide structural clustering

We clustered predicted structures at proteome scale with Foldseek v5.53465f0. A total of 1,124,360 proteins with mean pLDDT ≥ 70 entered the clustering analysis. Foldseek search was run with -c 0.8, -e 0.001 and --cov-mode 0.

To evaluate the effect of a sequence-identity condition on structure-based clustering, we repeated the analysis with the same structural matching parameters and added --min-seq-id 0.3, thereby retaining only representative–member matches with sequence identity of at least 30%. The two analyses differed only in whether this minimum sequence-identity threshold was applied.

### Mapping structural clusters to OrthoMCL orthogroups

Foldseek structural clusters and OrthoMCL orthogroups were mapped bidirectionally. When quantifying the number of orthogroups connected by a structural cluster, we considered only Foldseek clusters with at least two proteins, thereby excluding single-member clusters that contained no pairwise structural relationship. To assess structural heterogeneity within orthogroups, we included orthogroups with at least 10 members. A Foldseek cluster was counted as a retained structural subgroup only when it contained at least three members of the orthogroup. For each orthogroup, we recorded the number of retained subgroups and the proportion of Foldseek-mapped proteins retained after applying the within-group membership threshold.

### Structural reconnection of singleton proteins

We used OrthoFinder v2.5.5^6^ to independently identify proteins that sequence-based methods did not assign to multi-member orthogroups. OrthoFinder was run on predicted proteins from all 343 species with -S diamond, -M msa and -oa. Proteins classified as singletons by both OrthoFinder and OrthoMCL were mapped onto the Foldseek clusters. A singleton was considered structurally reconnected when it co-occurred with at least one other protein in a multi-member structural cluster.

### Gene-family size, structural subgroups and evolutionary state

Gene-family size was defined as the number of proteins in each OrthoMCL orthogroup. Orthogroup members were mapped to Foldseek clusters generated from models with mean pLDDT ≥ 70. The number of distinct retained Foldseek clusters within each orthogroup was used as its structural subgroup count. The relationship between orthogroup size and subgroup count was analysed using negative binomial type 2 regression (NB2). The response variable was the number of retained structural subgroups, and the predictor was the standardized natural logarithm of orthogroup size. 13,280 orthogroups with at least 10 members were included. NB2 was selected because the non-negative count response was markedly overdispersed, with a conditional variance greater than its conditional mean^34^. Spearman rank correlation was also used to describe the monotonic association.

Gene-family expansion and contraction assignments were obtained from the CAFE analysis of 332 yeast species reported by Lu et al.^15^. Using the published family-count matrix and CAFE results, orthogroups were classified as expanded, contracted or other. Expanded and contracted groups showed inferred copy-number gains and losses, respectively; all remaining orthogroups were classified as other. Overall differences in structural-subgroup number were assessed using a Kruskal–Wallis test, followed by two-sided Mann–Whitney U tests with Bonferroni correction for pairwise comparisons.

### Structural analysis of a representative orthogroup

We selected OG3630 as an illustrative case for detailed analysis of structural heterogeneity and its relationship to predicted function. Initially identified through an exploratory analysis of proteins with low sequence identity but high structural similarity, this orthogroup was suitable for further investigation because of its broad taxonomic coverage, high-confidence structural models and the presence of the annotated *S. cerevisiae* glutathione transferase Gtt1 (YIR038C), which served as a within-family structural and functional reference.

All 307 OG3630 protein sequences were aligned pairwise using Biopython’s Bio.Align.PairwiseAligner in global mode^35^, with the BLOSUM62 substitution matrix and gap-opening and gap-extension scores of −11 and −1, respectively. For each protein pair, the first optimal alignment was retained. Sequence identity was calculated as the percentage of identical amino acid residues across all alignment columns, including gap-containing columns. For structural comparisons, the two length-normalized TM-scores reported by US-align were averaged for each protein pair.

Foldseek assignments and structural relationships for all members of OG3630 were extracted from the proteome-wide clustering results and used to construct a within-orthogroup network. Nodes represent individual proteins and are coloured by Foldseek structural cluster. An edge was drawn when a pair met the structural-similarity criteria used for proteome-wide clustering. Self-edges were removed. The network was visualized with Cytoscape v3.10.3^36^.

For each Foldseek subgroup, we calculated the mean TM-score between every member and all other members in the same cluster. The protein with the highest mean within-cluster TM-score was selected as the cluster center. Centers of the main subgroups were aligned to the corresponding *S. cerevisiae* reference protein YIR038C and visualized in ChimeraX to compare conserved cores, local conformational differences and additional structural elements.

Geometric features were extracted from predicted structures using Geometricus v0.3.0^37^. Moment invariants were calculated for overlapping 16-residue sequence windows and spatial neighbourhoods with a radius of 10 Å, then discretized into shape-mers at a resolution of 4 to generate separate protein count vectors. Radius-based count vectors were analysed by principal component analysis, and the first two components were used to visualize structural shape space. Proteins were annotated by Foldseek cluster and major phylogenetic lineage.

### DeepFRI function prediction and functional similarity

Molecular functions were predicted with DeepFRI v1.0^16^. DeepFRI extracts the sequence from each predicted PDB structure, constructs a residue contact graph and uses pretrained graph convolutional networks to predict Gene Ontology and Enzyme Commission terms.

To quantify overall functional similarity within representative orthogroups, scores for Molecular Function, Biological Process, Cellular Component and Enzyme Commission terms were concatenated in a common order to form a 6,315-dimensional vector for each protein. Following previous work^38^, predictions below 0.1 were set to zero to reduce low-score noise. Cosine similarity was calculated for all non-redundant protein pairs, which were classified as within-cluster or between-cluster according to their Foldseek assignments. Only Foldseek clusters with functional vectors available for at least three proteins were included. Each cluster’s mean within-cluster cosine similarity was compared with the pooled mean of all between-cluster pairs using a one-sided permutation test (9,999 protein-label permutations preserving cluster sizes). Benjamini–Hochberg correction was applied across tested clusters within each orthogroup; adjusted *P* < 0.05 defined significance.

A more stringent threshold was used for individual Molecular Function terms. Following the calibration guidance for DeepFRI v1.0 with PDB inputs, scores of at least 0.35 were treated as high-confidence predictions^39^ and used to select and display representative terms and compare scores among structural subgroups. Molecular-function term scores were summarized as mean DeepFRI prediction scores across retained proteins within each Foldseek cluster, with missing protein–term entries after filtering set to zero.

### Cross-species sequence and structural conservation

Using *S. cerevisiae* as the common reference, we performed pairwise OrthoFinder analyses between its proteome and each target yeast proteome and extracted all cross-species protein combinations from orthogroups shared by the two species. Sequence similarity was calculated by reciprocal DIAMOND v2.0.11 blastp searches^40^, alternately using the target and *S. cerevisiae* proteomes as queries. Percentage sequence identities from the two directions were averaged.

Structural similarity for the corresponding protein pairs was calculated with US-align v20220924. We retained the first TM-score reported by US-align, which was normalized by the length of the target-species protein. Downstream analyses included only pairs for which both structures had mean pLDDT ≥ 70. TM-score ≥ 0.5 defined high structural similarity;mean sequence identity below 30% and at least 70% defined low and high sequence identity, respectively.

For representative species, we analyzed the relationship between mean sequence identity and TM-score. For each target species, we then calculated the fraction of valid protein pairs with high structural similarity and, within that set, the fractions with low and high sequence identity. Trends in these measures were evaluated against relative evolutionary distance from *S. cerevisiae*. Relative evolutionary distance was calculated from the time-calibrated phylogeny of 332 yeast species reported by Shen et al.^1^. For each target species, distance was defined as the sum of branch lengths along the path connecting it to *S. cerevisiae* (patristic distance), retaining the original branch-length scale without further normalization. Distance-based analyses included the 331 non-reference yeast species.

Linear (*y* = *ax*) and exponential (*y* = *a*e⁻ᵇ*ˣ* + *c*) functions were fitted by unweighted least squares, with parameters constrained to ensure that fitted proportions remained within [0, 1] over the observed distance range (0.098–8.084). The linear fit in Fig. 4e was constrained to pass through the origin, and the exponential fit in Fig. 4f was constrained such that *a* + *c* = 1. Shaded regions represent pointwise 95% confidence intervals for the fitted mean, estimated by bootstrap resampling of species with replacement (5,000 replicates) and refitting the constrained models. Associations with distance were also assessed using Spearman rank correlations with two-sided *P* values.

### Best structural matches and sequence-adjusted structural residuals

Using *S. cerevisiae* protein structures as queries, we searched predicted structures from 331 other Saccharomycotina species and 11 outgroups for the best structural counterparts with Foldseek easy-search. Matches were retained if the Foldseek match probability was 1, the E-value was ≤ 1 × 10⁻³, query and target coverage were both at least 0.80, and mean pLDDT was at least 70 on both sides. Only one representative match was retained for each query–target species combination, prioritizing the lowest E-value and breaking ties using the highest bit score followed by additional alignment and structural quality criteria.

To assess agreement between structural searches and sequence homology, queries and their targets were mapped to sequence-based OGs, and the proportion of matches within the same OG was calculated. For a pair consisting of query protein *i* and target species *s*, sequence divergence was defined using the percentage sequence identity, pident, reported by Foldseek:

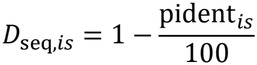

Weighted histogram-based gradient boosting with a monotonically non-increasing constraint was used to estimate the conditional median TM-score as a function of sequence divergence. Five-fold cross-validation was grouped by query protein, placing all pairs from the same query in the same fold. Each pair was assigned a weight proportional to 1/*n*_i_, where *n*_i_ is the number of valid target species for query *i*, giving each query equal total weight within each training fold. For a pair in fold *k*, the predicted TM-score was obtained from a model trained on the remaining four folds:

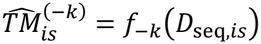

The out-of-fold residual for each protein pair was defined as:

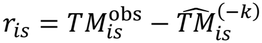

At the query level, SAFR was obtained as the median of its out-of-fold residuals across target species:

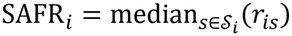

Here, S_i_ denotes the set of Saccharomycotina target species with valid matches for query *i*. A positive SAFR indicates that observed structural similarity is above the overall expectation at that degree of sequence divergence, whereas a negative SAFR indicates that it is below the expectation. Calculation of all three metrics required each query to have a best structural match in at least 50 Saccharomycotina target species. The resulting dataset comprised 3,233 queries and 899,159 query–species matches.

Absolute median TM-score was defined as the median observed TM-score for the same query across target species:

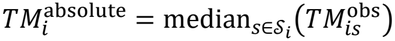

Median sequence identity was calculated across the same set of query–species matches. Absolute median TM-score describes overall protein structural similarity, whereas SAFR describes additional structural retention after adjustment for sequence divergence.

### Protein attributes and preprocessing

Each *S. cerevisiae* query protein was treated as the unit of analysis for its SAFR and absolute median cross-species TM-score. We considered 24 scalar attributes. Sequence-derived attributes included protein length, mean amino acid biosynthetic cost, mean hydrophobicity, net charge per residue, low-complexity fraction, predicted disorder fraction, transmembrane residue fraction, transmembrane segment count and signal-peptide residue fraction. Structural and domain attributes included structural core fraction, relative contact order, mean residue contacts, helix fraction, β-structure fraction, low-pLDDT fraction, Pfam domain count and Pfam coverage. Expression and turnover attributes included protein abundance, mean mRNA expression, protein half-life and protein replacement rate. Evolutionary and functional attributes comprised within-species *d*N/*d*S, essentiality and complex membership.

Within-species *d*N/*d*S values were derived from sequence comparisons among *S. cerevisiae* strains^2^. Protein abundance data, Pfam domain annotations, gene-essentiality data and protein complex annotations were retrieved through the YeastMine templates in AllianceMine using SGD-curated *S. cerevisiae* data^41^. Multi-strain mean mRNA expression^42^ and protein half-life^43^ and replacement-rate measurements^44^ were taken from the published datasets. Low-pLDDT fraction was the proportion of residues with pLDDT < 50. Residue solvent-accessible surface area was calculated using the Shrake–Rupley algorithm^45^ and divided by the maximum accessible surface area of the corresponding amino acid to obtain relative solvent accessibility (RSA)^46^. Structural core fraction was the proportion of residues with RSA < 0.10 among residues with pLDDT ≥ 70. Pfam coverage was calculated as the fraction of residues covered by annotated Pfam domains. Mean hydrophobicity used the Cid scale^47^. Net charge at pH 7 was estimated using Biopython^35^ and normalized by sequence length. Mean amino acid biosynthetic cost was calculated by weighting published protein-cost estimates (*k*ₘₐₓ) by amino acid composition^48^.

DSSP^49^ assignments from the reference structures were summarized as helix (H/G/I) and β-structure (E/B) fractions among assigned residues. SEG (window 12, low/high complexity thresholds 2.2/2.5)^50^, IUPred2A in long-disorder mode (score > 0.5)^51^ and local DeepTMHMM 1.0^52^ predictions provided low-complexity, disorder and membrane-related attributes from FASTA sequences. DeepTMHMM states M/B defined transmembrane residues and contiguous segments; state S defined signal-peptide residues. Structural contacts were defined between Cα atoms at distances ≤ 8 Å, excluding residue pairs separated by two or fewer sequence positions. With *N_c_* contacts and sequence length L, relative contact order was the mean sequence separation of contacting pairs divided by L, and mean residue contacts equalled 2*Nc*/L. DSSP and contact attributes used the full reference chain.

Protein length, abundance, half-life and replacement rate were transformed using ln(*x*); *d*N/*d*S and Pfam domain count used ln(1 + *x*). Mean mRNA expression was calculated as the mean of log₂(TPM + 1) across strains, and binary attributes were encoded as 0/1. All model inputs and the response were standardized using the corresponding training data, with predictions returned to the original response scale.

### Neural network selection and prediction

Attribute selection used 1,817 proteins with complete candidate inputs and cross-validation grouped by OG. A separate set of 1,111 proteins was held out by OG, with no OG overlap between training and test sets. Test performance was evaluated for proteins with complete data for all selected attributes: 1,111 for SAFR and 1,028 for TM-score. Preprocessing, early stopping and attribute selection were performed using only the training data.

Stochastic gates (STG)^17^ multiplied inputs by learnable clipped Gaussian gates (noise standard deviation 0.5). Training minimized mean squared error plus a penalty on the expected number of active gates. Thirty configurations combined hidden layers of 16, 32→16 or 64→32 units, learning rates of 0.001 or 0.003, and sparsity penalties of 0.003, 0.006, 0.01, 0.02 or 0.04. Each was assessed by inner four-fold OG cross-validation with five seeds. Configurations within 0.01 *R*² of the best inner-CV result were ranked by mean number of attributes in the fold-specific unions and then *R*². The selected configuration was refitted on the full training portion with five seeds; deterministic gates > 0.5 defined five lists whose union formed a candidate subset. Networks using the selected inputs were then retrained with gate values fixed at 1 and the sparsity penalty removed.

Both outcomes followed the same selection procedure, performed separately within four outer OG training folds and on the full training set. Local refinement comprised one round of single-attribute additions, deletions and up to 36 replacements, retaining the unchanged subset as a candidate. Operations were evaluated using the corresponding fold-specific STG subsets as starting lists and ranked by the same inner-CV tolerance and attribute-count rule. Three variants—STG-gated networks, fixed-subset refitting and locally refined refitting—were compared by mean outer-fold *R*². Among variants within 0.01 *R*² of the highest score, the variant with the fewest selected attributes in its full-training fit was chosen, with higher *R*² breaking size ties. Locally refined refitting was selected for both outcomes. After selection, the fixed nine-attribute SAFR subset was additionally evaluated by three repeats of four-fold OG cross-validation.

Fully connected networks with tanh hidden layers and linear outputs were implemented in PyTorch 2.7.1^53^ and trained using full-batch Adam (weight decay 0.0001). For each seed, 15% of training OGs were reserved for early stopping, checked every 10 epochs from epoch 200 (patience 200; maximum 3,000). Networks were then reinitialized with the same seed and refitted on the full training portion for the selected epoch count. Final hidden layers were 64→32 for SAFR and 32→16 for TM-score, both with a learning rate of 0.003. The selected STG sparsity penalty was 0.01 for both outcomes. Five-network mean predictions were evaluated by *R*^2^ and root mean squared error (RMSE) on the original response scales.

Both final subsets included protein length, low-pLDDT fraction, structural core fraction, Pfam coverage, helix fraction, relative contact order and mean residue contacts. The SAFR subset additionally contained mean hydrophobicity and Pfam domain count; the TM-score subset contained *d*N/*d*S, protein abundance and predicted disorder fraction.

### Model interpretation

First-order accumulated local effects (ALE)^18^ were calculated using the frozen five-network ensembles and all query proteins with complete data for the inputs selected for each model (SAFR, *n* = 3,233; TM-score, *n* = 2,972). Each attribute was divided into up to 20 quantile intervals, merging duplicate boundaries and empty intervals. Mean prediction differences between each interval’s upper and lower limits were accumulated and centred using interval frequencies. Pointwise 95% confidence intervals were estimated from 2,000 OG-cluster bootstrap replicates, resampling OGs with replacement while retaining their constituent proteins. The frozen models and original quantile boundaries were held fixed during bootstrapping. Centred ALE responses and their confidence intervals were displayed as curves against attribute values, in the original prediction units. Histograms showed the distributions of attribute values among eligible proteins, with frequencies displayed on logarithmic secondary axes. Histogram binning was used only for visualization and did not affect ALE estimation.

For SAFR ablation analyses, individual attributes and the joint group comprising structural core fraction, relative contact order and mean residue contacts were removed from the fixed nine-attribute subset. Networks were retrained with the remaining attributes under the same settings and three repeats of four-fold OG cross-validation. Predictive contributions were the paired decreases in mean fold *R*^2^ relative to the nine-attribute baseline.

### Functional category analysis

KEGG PATHWAY annotations and KEGG BRITE sce02000 defined the functional categories and transporter subtypes^54^. Cross-species median sequence identity, absolute median TM-score and SAFR were summarized for the same query proteins. Ten predefined functional categories and eligible BRITE L1/L2 transporter subtypes were compared with all remaining proteins in the common three-metric background. Comparisons were performed only when both the member and non-member groups contained at least 20 proteins, with all eligible proteins included in each group. Group differences were calculated as the member-minus-non-member mean divided by the corresponding outcome’s sample standard deviation in the full common background. Two-sided tests used OG-clustered CR1 standard errors^55^ and a *t*-distribution with *G* − 1 degrees of freedom, where *G* is the number of OGs.

Benjamini–Hochberg correction was applied separately for each outcome within the functional-category, transporter L1 and transporter L2 families; adjusted *P* < 0.05 defined significance. Observed distributions were shown as grouped violin plots and standardized differences as heatmaps.

### Functional enrichment

Functional enrichment analysis was performed using DAVID^56^, with all 3,233 query proteins as the background. High- and low-SAFR groups were defined by the 85th and 15th percentiles, respectively, including all proteins tied at the thresholds. Proteins with median TM-score ≥ 0.5 and median sequence identity ≥ 70% were assigned to the high-sequence-identity–high-structural-similarity group (*n* = 329); proteins with median TM-score ≥ 0.5 and median sequence identity < 30% were assigned to the low-sequence-identity–high-structural-similarity group (*n* = 559). For both SAFR-tail and TM-score group enrichment analyses, significance was defined as a Benjamini–Hochberg-adjusted *P* value < 0.05, as reported by DAVID. GO root terms were omitted from the enrichment plots. Bubble plots showed fold enrichment, gene count and −log₁₀(BH-adjusted *P*). The annotation categories, enrichment results and corresponding protein lists are provided in the Source Data.

### Structure-based transcription factor screening and network construction

Known transcription factors from 12 reference yeast species were collected from YEASTRACT+^57^ and JASPAR^58^ and matched and deduplicated using DIAMOND blastp. Their predicted structures were used as Foldseek easy-search queries against the structural proteomes of all 343 fungi, retaining up to 10,000 matches per query and applying an E-value threshold of 1 × 10^−3^. Foldseek matches were combined with US-align results, using sequence identity reported by Foldseek and query-length-normalized TM-scores from US-align. After filtering for mean pLDDT ≥ 70 in both query and target structures, only the alignment with the highest TM-score was retained for each unordered protein pair. Pairs were retained when the Foldseek probability was 1, query coverage was at least 80% and TM-score was at least 0.5. This procedure retained 70 reference transcription factors with valid structural matches and 33,251 candidate proteins.

Distinct target proteins were counted as candidates after excluding the retained reference TFs. Each candidate was provisionally assigned to the family of the reference TF with the highest US-align TM-score. Reference and candidate proteins were mapped onto the global Foldseek structural network to retrieve their nodes, pairwise connections and cluster assignments. Members of the same Foldseek cluster were then collapsed into a cluster-level node. An edge was drawn between two cluster-level nodes when at least one structural-similarity edge connected their members in the original network.

For each cluster, the most abundant transcription factor family was used as the dominant family for node colouring. For the small number of clusters containing more than one family, the complete family composition and member proportions were retained rather than treating the cluster as unequivocally assigned. The number of distinct TF families in each cluster was calculated after excluding proteins labelled Uncertain. The final network was visualized in Cytoscape.

### Transcription factor family annotation and manual curation

Reference TF families were annotated by integrating source-database annotations, protein descriptions and InterProScan results^59^. Initial hierarchical classifications incorporated transcription factor class, DNA-binding-domain family and specific subtype, based on names and family assignments from YEASTRACT+ and JASPAR together with DNA-binding domains, InterPro domains and other functional signatures detected by InterProScan. Entries with discordant database and InterProScan evidence, ambiguous family assignments or no canonical DNA-binding domain were reviewed manually. Protein descriptions, integrated InterPro evidence, domain and signature composition and known biological properties of the candidate family were considered jointly, and inaccurate or overly broad assignments were revised. Proteins for which evidence remained insufficient or irreconcilably conflicting were classified as Uncertain. Curated family assignments were used for composition analyses and network annotation.

### Selection of Uga3-related candidate proteins

To evaluate structure-guided discovery of remote transcriptional regulators, *S. cerevisiae* Uga3 was used as the reference to identify Uga3-related candidates in *K. marxianus* and *Y. lipolytica*. Only models with mean pLDDT ≥ 70 were considered. In each species, the selected protein had both the highest mean pLDDT and the highest TM-score to *S. cerevisiae* Uga3 among the candidates, and its sequence identity to the reference was below 30%. These proteins were taken forward for gene deletion and phenotypic analysis of GABA utilization.

### Gene deletion and phenotypic analysis of GABA utilization

#### Strains, plasmids and gene deletion

All strains and plasmids used in this study are listed in Supplementary Table 1. *Escherichia coli* DH5α was used for plasmid construction and propagation. CRISPR–Cas9-mediated genome editing was used in *S. cerevisiae* and *K. marxianus*. A dual-plasmid system comprising pRS42H and p414-TEF1p-Cas9-CYC1t was used for *S. cerevisiae*^60^, and pUCC001 was used for *K. marxianus*^61^. Gene deletion in *Y. lipolytica* was achieved by marker-assisted homologous recombination^62^.

Donor DNA fragments were amplified with KOD One High-Fidelity DNA Polymerase (Toyobo). Homology arms were 500 bp for *S. cerevisiae* and 1,000 bp for *K. marxianus* and *Y. lipolytica*. Plasmids were assembled by Gibson assembly using the ClonExpress MultiS One Step Cloning Kit (Vazyme). For CRISPR–Cas9-mediated transformation of *K. marxianus*, 1.5 μg of the gRNA expression cassette and 2 μg of donor DNA were introduced by lithium acetate-mediated transformation^63^. For *S. cerevisiae*, 0.5 μg of gRNA and 1.5 μg of donor DNA were transformed as described previously^64^. Homologous recombination in *Y. lipolytica* used 5 μg of donor DNA and a lithium acetate protocol^65^. The primers used in this study are listed in Supplementary Table 2.

#### Media and growth conditions

YPD medium (10 g l^−1^ yeast extract, 20 g l^−1^ peptone and 20 g l^−1^ glucose) was used for routine cultivation and transformation of *S. cerevisiae*, *K. marxianus* and *Y. lipolytica*. LB medium (5 g l^−1^ yeast extract, 10 g l^−1^ peptone and 10 g l^−1^ NaCl) was used to culture *E. coli* during plasmid construction and propagation. Synthetic defined minimal medium contained 20 g l^−1^ glucose, 14.4 g l^−1^ KH_2_PO_4_, 0.5 g l^−1^ MgSO_4_·7H_2_O, 7.5 g l^−1^ (NH_4_)_2_SO_4_, 2 ml l^−1^ trace-metal solution and 1 ml l^−1^ vitamin solution^66^. The pH was adjusted to 6.5 with 2 M NaOH. For GABA minimal medium, ammonium sulfate was omitted and replaced with 20 mM GABA; all other components were unchanged. The trace-metal solution contained 4.5 g l^−1^ CaCl_2_·2H_2_O, 4.5 g l^−1^ ZnSO_4_·7H_2_O, 3 g l^−1^ FeSO_4_·7H_2_O, 1 g l^−1^ H_3_BO_3_, 1 g l^−1^ MnCl_2_·4H_2_O, 0.4 g l^−1^ Na_2_MoO_4_·2H_2_O, 0.3 g l^−1^ CoCl_2_·6H_2_O, 0.3 g l^−1^ CuSO_4_·5H_2_O, 0.1 g l^−1^ KI and 15 g l^−1^ EDTA. The vitamin solution contained 50 mg l^−1^ biotin, 200 mg l^−1^ p-aminobenzoic acid, 1 g l^−1^ nicotinic acid, 1 g l^−1^ calcium pantothenate, 1 g l^−1^ pyridoxine HCl, 1 g l^−1^ thiamine HCl and 25 g l^−1^ myo-inositol.

Seed cultures (20 ml) of *S. cerevisiae* and *Y. lipolytica* were grown for 12 h at 30 °C and 220 r.p.m. in 250-ml shake flasks. Cells were then collected, adjusted to an initial OD_600_ of 0.2 and inoculated into 30 ml of fresh fermentation medium in 250-ml flasks. Cultures were incubated for 60 h under the same temperature and agitation conditions. Seed and fermentation cultures of *K. marxianus* were grown at 37 °C and 200 r.p.m.; all other parameters were unchanged. Each strain was cultured in three independent shake flasks per condition.

### Statistical analysis and reproducibility

Data processing and statistical analyses were performed in Python v3.10 using pandas, NumPy, SciPy and related packages. Tests were two-sided where applicable. Unless stated otherwise, *P* < 0.05 was considered statistically significant.

Spearman rank correlation was used to assess associations between continuous variables. Overall differences in continuous distributions among categories were tested using Kruskal–Wallis tests. Where applicable, pairwise comparisons used two-sided Mann–Whitney U tests with Bonferroni correction. For analyses using false discovery rate correction, FDR < 0.05 was considered statistically significant. Comparisons of structural similarity, sequence identity and protein-function vectors used the prespecified TM-score, sequence-identity and DeepFRI score thresholds described above.

Analysis scripts, raw-data processing workflows and intermediate result files were retained to support reproducibility.

### Phylogenetic-tree visualization and annotation

The time-calibrated phylogeny of 332 Saccharomycotina species was imported from Newick format into R v4.3.3. The tree was read with ape^67^ and visualized in a circular layout with ggtree^68^. Outer annotation tracks, including lineage assignments, total protein counts and the proportion of high-confidence predicted structures, were added with ggtreeExtra^69^.

### Protein structure visualization

Protein structure models were visualized with UCSF ChimeraX v1.11^70^.

### Code availability

All custom code and scripts used in this study are publicly available on GitHub at https://github.com/jmchawang/yeast-structural-proteomics.

## Figures and legends

**Supplementary Fig. 1:**
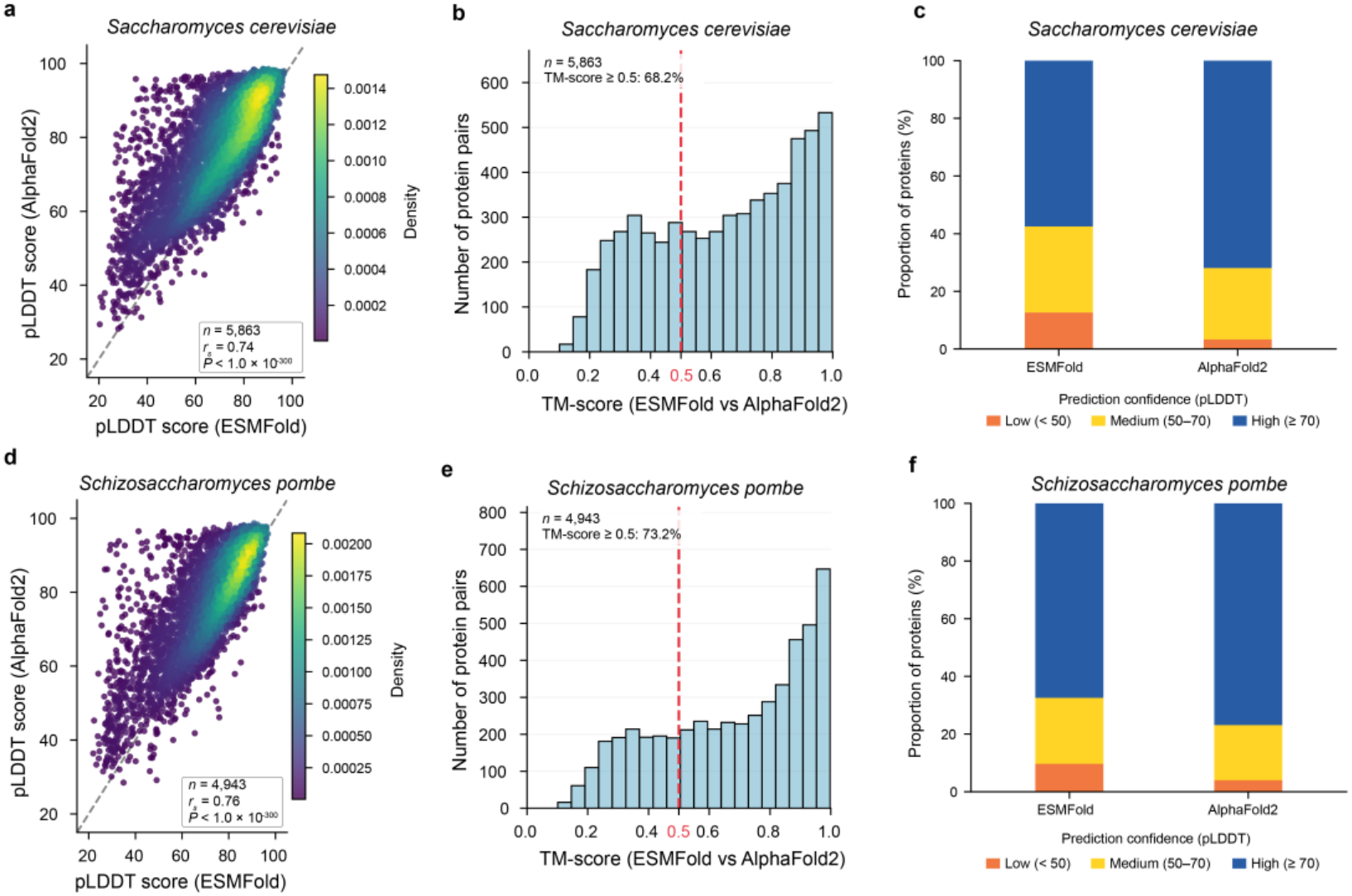
Comparison of ESMFold and AlphaFold2 predictions in two yeast species. **a,** Comparison of mean pLDDT between ESMFold and AlphaFold2 predictions for 5,863 *Saccharomyces cerevisiae* proteins. Colours indicate point density; the dashed line denotes equal scores. **b,** Distribution of TM-scores between predictions for *S. cerevisiae*. The dashed line marks TM-score = 0.5, reached by 68.2% of protein pairs. **c,** Prediction-confidence composition for *S. cerevisiae*. Low, medium and high confidence are defined by mean pLDDT < 50, 50–< 70 and ≥ 70, respectively. **d,** Comparison of mean pLDDT between predictions for 4,943 *Schizosaccharomyces pombe* proteins, displayed as in **a**. **e,** Distribution of TM-scores between predictions for *S. pombe*; 73.2% of protein pairs have TM-score ≥ 0.5. **f,** Prediction-confidence composition for *S. pombe*, using the thresholds defined in **c**.

**Supplementary Fig. 2:**
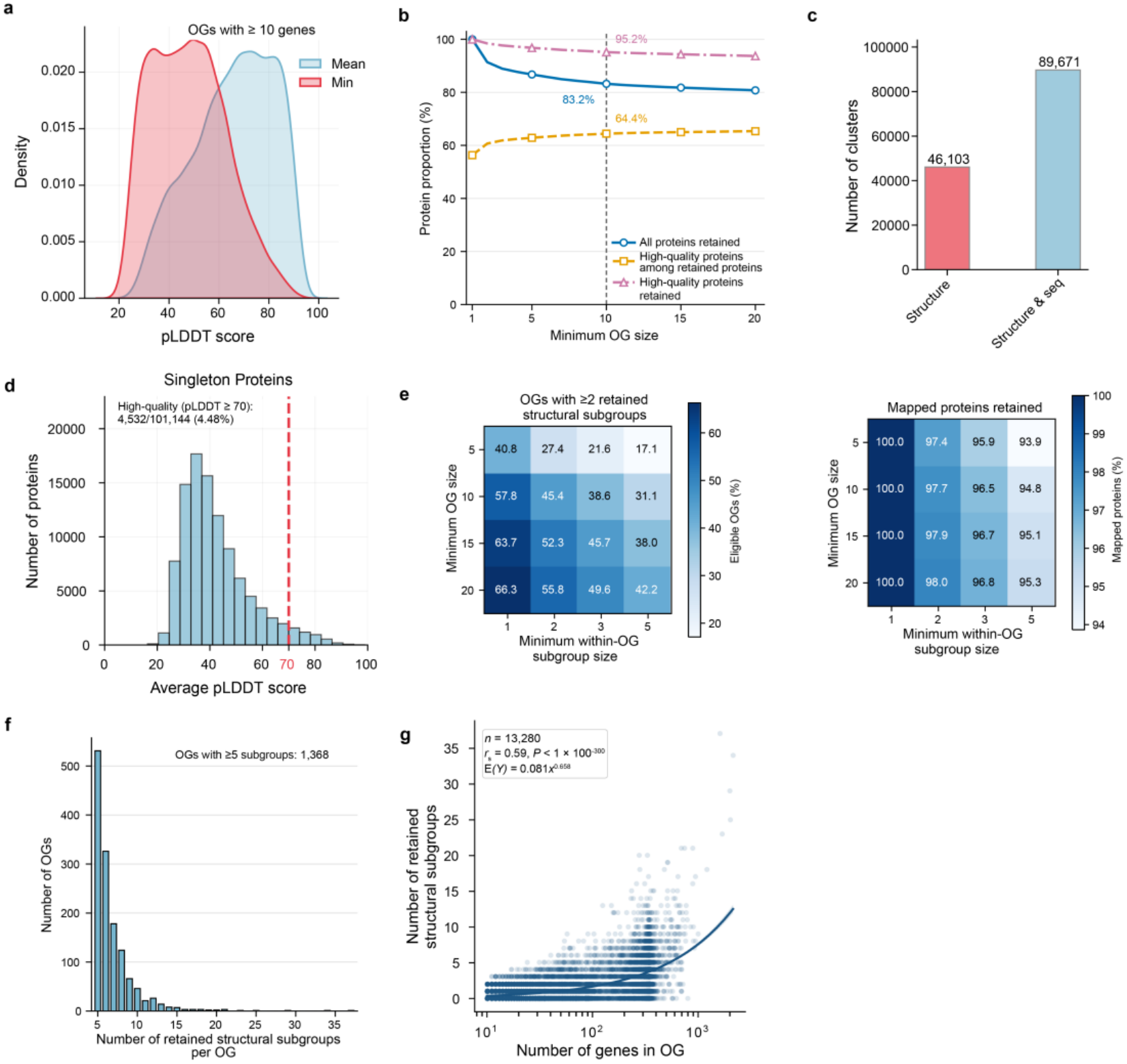
Filtering sensitivity and distributional features of orthogroups and structural subgroups. **a,** Distributions of the mean and minimum protein-level pLDDT scores within OGs containing at least ten genes. **b,** Effects of minimum OG size on protein retention and prediction confidence. Curves show the fraction of all proteins retained, the high-confidence fraction among retained proteins and the fraction of all high-confidence proteins retained. The dashed line marks an OG-size threshold of ten. **c,** Numbers of Foldseek clusters obtained using structural criteria alone or combined structural and sequence criteria. **d,** Distribution of available mean pLDDT scores for proteins classified as singletons by both OrthoMCL and OrthoFinder. The dashed line marks the high-confidence threshold of 70. **e,** Sensitivity of structural subgroup analysis to minimum OG size and minimum within-OG subgroup size. Heatmaps show the percentage of eligible OGs with at least two retained subgroups (left) and the percentage of mapped proteins retained (right). **f,** Distribution of structural subgroup numbers among the 1,368 OGs containing at least five retained subgroups. **g,** Relationship between OG size and retained structural subgroup number. Each point represents an OG; the curve shows the fitted mean from negative binomial regression.

**Supplementary Fig. 3:**
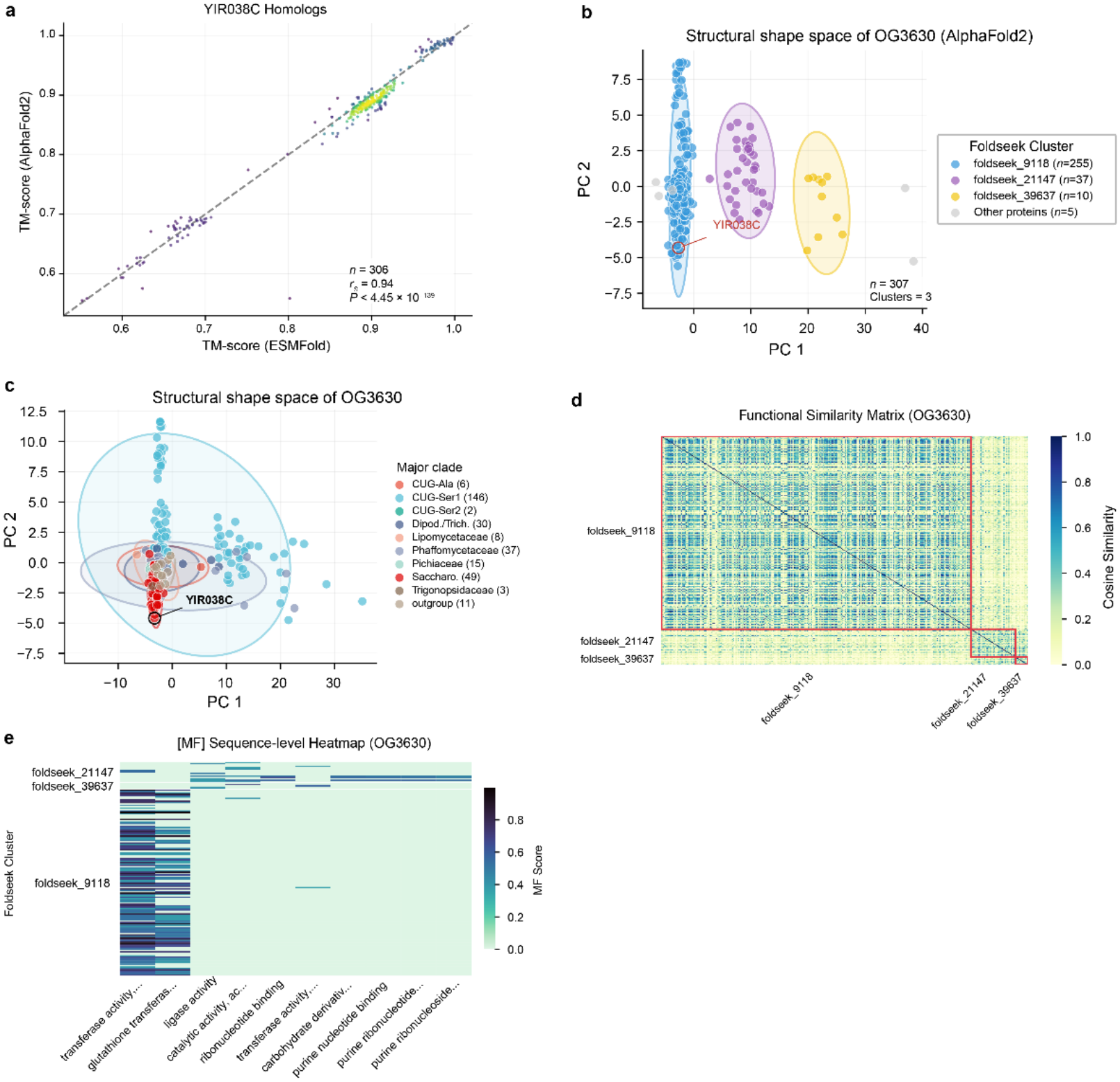
Cross-model structural comparisons and functional profiles of OG3630. **a,** Comparison of TM-scores between YIR038C and the other 306 OG3630 proteins using ESMFold and AlphaFold2 predictions. Colours indicate point density; the dashed line denotes equal TM-scores. **b,** Principal component analysis of Geometricus features derived from AlphaFold2 structures, coloured by Foldseek cluster. YIR038C is highlighted. **c,** Principal component analysis of Geometricus features derived from ESMFold structures, coloured by major phylogenetic lineage. YIR038C is highlighted. **d,** Matrix of pairwise cosine similarities between OG3630 functional vectors, ordered by Foldseek cluster. Red outlines mark within-cluster blocks. **e,** Protein-level DeepFRI molecular-function prediction scores grouped by Foldseek cluster. Rows represent proteins, and columns represent selected GO terms.

**Supplementary Fig. 4:**
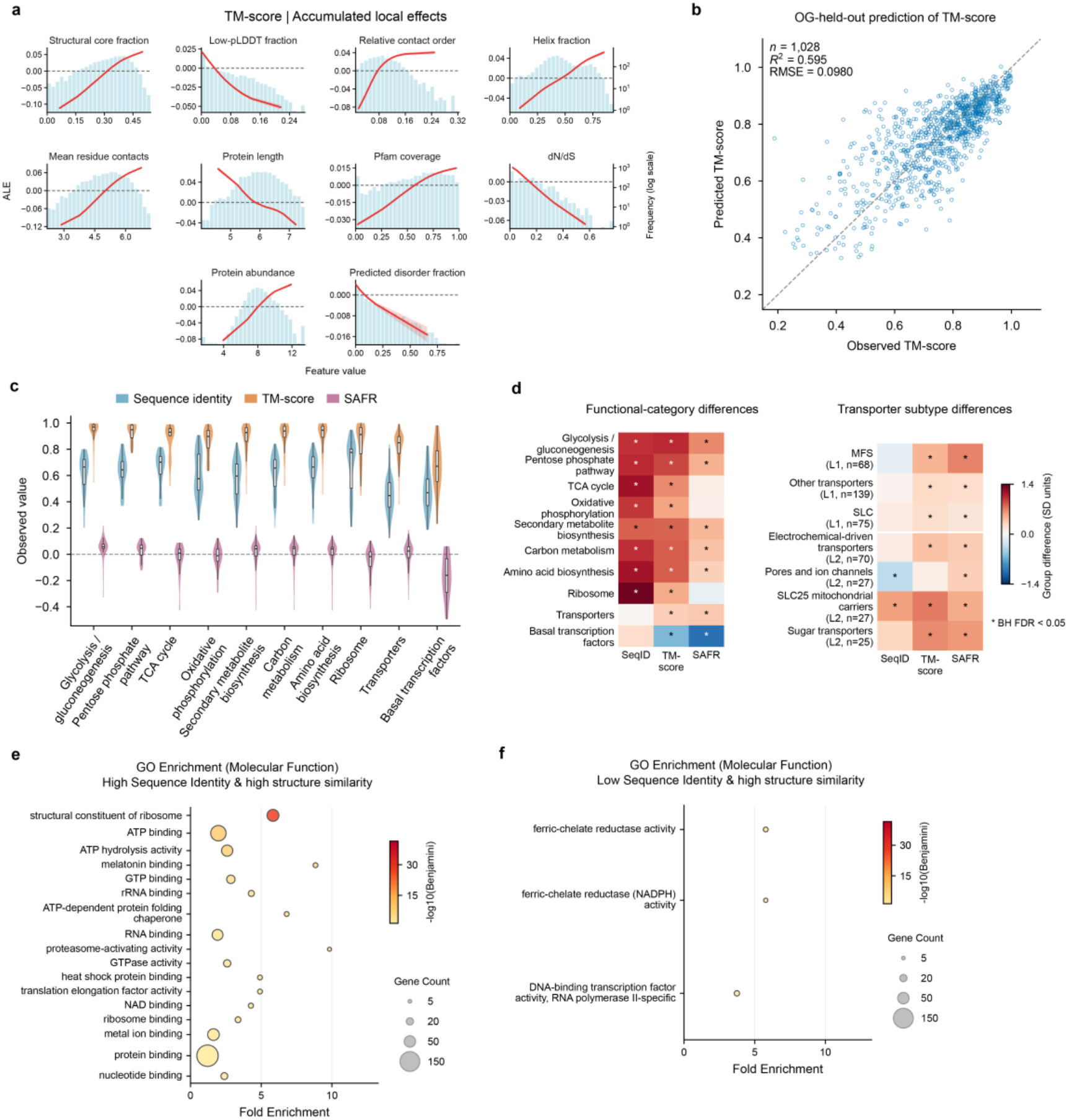
Functional profiles and prediction of cross-species structural conservation. **a,** First-order accumulated local effects (ALE) of the ten selected attributes on predictions from the frozen TM-score neural network ensemble, calculated for 2,972 query proteins with complete inputs. Curves, confidence intervals and histograms are displayed as described in Fig. 5c. **b,** Prediction of median TM-score for 1,028 proteins in the OG-held-out test set using the ten-attribute neural network model. Predictions are averaged across five networks trained with different seeds; the dashed line denotes equal predicted and observed values. **c,** Distributions of cross-species median sequence identity, median TM-score and SAFR across ten functional categories. Sequence identity is expressed as a fraction; the dashed line marks SAFR = 0. **d,** Comparisons of members and non-members of functional categories and transporter L1/L2 subtypes. Colours show member-minus-non-member mean differences in background standard-deviation units. Asterisks denote BH-adjusted *P* < 0.05 from tests using OG-clustered standard errors. Parentheses indicate member counts. **e,f,** GO molecular function enrichment among all proteins in the high-sequence-identity (**e**) and low-sequence-identity (**f**) groups. Both groups require median TM-score ≥ 0.5; median sequence identity is ≥ 70% in **e** and < 30% in **f**. Enrichment used all 3,233 query proteins as the background. Bubble size indicates gene count, and colour indicates −log₁₀(BH-adjusted *P*); only terms with BH-adjusted *P* < 0.05 are shown.

## References

1 Shen, X. X. et al. Tempo and Mode of Genome Evolution in the Budding Yeast Subphylum. Cell 175, 1533–1545.e20, doi:10.1016/j.cell.2018.10.023 (2018).

2 Peter, J. et al. Genome evolution across 1,011 Saccharomyces cerevisiae isolates. Nature 556, 339–344, doi:10.1038/s41586-018-0030-5 (2018).

3 Opulente, D. A. et al. Genomic factors shape carbon and nitrogen metabolic niche breadth across Saccharomycotina yeasts. Science 384, eadj4503, doi:10.1126/science.adj4503 (2024).

4 Wagner, J. M. & Alper, H. S. Synthetic biology and molecular genetics in non-conventional yeasts: Current tools and future advances. Fungal Genet. Biol. 89, 126–136, doi:10.1016/j.fgb.2015.12.001 (2016).

5 Li, L., Stoeckert, C. J., Jr. & Roos, D. S. OrthoMCL: identification of ortholog groups for eukaryotic genomes. Genome Res. 13, 2178–2189, doi:10.1101/gr.1224503 (2003).

6 Emms, D. M. & Kelly, S. OrthoFinder: phylogenetic orthology inference for comparative genomics. Genome Biol. 20, 238, doi:10.1186/s13059-019-1832-y (2019).

7 Rost, B. Twilight zone of protein sequence alignments. Protein Eng. 12, 85–94 (1999).

8 Gu, X. Functional divergence in protein (family) sequence evolution. Genetica 118, 133–141 (2003).

9 Orengo, C. A. & Thornton, J. M. Protein families and their evolution—a structural perspective. Annu. Rev. Biochem. 74, 867–900, doi:10.1146/annurev.biochem.74.082803.133029 (2005).

10 Forslund, S. K., Kaduk, M. & Sonnhammer, E. L. L. in Evolutionary Genomics: Statistical and Computational Methods (ed. Anisimova, M.) 469–504 (Humana, 2019).

11 Chothia, C. & Lesk, A. M. The relation between the divergence of sequence and structure in proteins. EMBO J. 5, 823–826 (1986).

12 Jumper, J. et al. Highly accurate protein structure prediction with AlphaFold. Nature 596, 583–589, doi:10.1038/s41586-021-03819-2 (2021).

13 Lin, Z. et al. Evolutionary-scale prediction of atomic-level protein structure with a language model. Science 379, 1123–1130 (2023).

14 van Kempen, M. et al. Fast and accurate protein structure search with Foldseek. Nat. Biotechnol. 42, 243–246, doi:10.1038/s41587-023-01773-0 (2024).

15 Lu, H. et al. Yeast metabolic innovations emerged via expanded metabolic network and gene positive selection. Mol. Syst. Biol. 17, e10427 (2021).

16 Gligorijević, V. et al. Structure-based protein function prediction using graph convolutional networks. Nat. Commun. 12, 3168 (2021).

17 Yamada, Y., Lindenbaum, O., Negahban, S. & Kluger, Y. Feature selection using stochastic gates. In Proceedings of the 37th International Conference on Machine Learning 119, 10648–10659 (PMLR, 2020).

18 Apley, D. W. & Zhu, J. Visualizing the effects of predictor variables in black box supervised learning models. J. R. Stat. Soc. Ser. B (Stat. Methodol.) 82, 1059–1086 (2020).

19 Franzosa, E. A. & Xia, Y. Structural determinants of protein evolution are context-sensitive at the residue level. Mol. Biol. Evol. 26, 2387–2395 (2009).

20 Drummond, D. A., Bloom, J. D., Adami, C., Wilke, C. O. & Arnold, F. H. Why highly expressed proteins evolve slowly. Proc. Natl. Acad. Sci. U.S.A. 102, 14338–14343 (2005).

21 Ahmed, T. et al. Structure of the ancient TRPY1 channel from Saccharomyces cerevisiae reveals mechanisms of modulation by lipids and calcium. Structure 30, 139–155.e5 (2022).

22 Shrivastava, I. H. & Bahar, I. Common mechanism of pore opening shared by five different potassium channels. Biophys. J. 90, 3929–3940 (2006).

23 Ruprecht, J. J. et al. The molecular mechanism of transport by the mitochondrial ADP/ATP carrier. Cell 176, 435–447.e15, doi:10.1016/j.cell.2018.11.025 (2019).

24 Illergård, K., Ardell, D. H. & Elofsson, A. Structure is three to ten times more conserved than sequence—a study of structural response in protein cores. Proteins 77, 499–508, doi:10.1002/prot.22458 (2009).

25 Konaté, M. M. et al. Molecular function limits divergent protein evolution on planetary timescales. eLife 8, e39705 (2019).

26 Gilson, A. I., Marshall-Christensen, A., Choi, J.-M. & Shakhnovich, E. I. The role of evolutionary selection in the dynamics of protein structure evolution. Biophys. J. 112, 1350–1365 (2017).

27 Williams, S. G. & Lovell, S. C. The effect of sequence evolution on protein structural divergence. Mol. Biol. Evol. 26, 1055–1065 (2009).

28 Worth, C. L., Gong, S. & Blundell, T. L. Structural and functional constraints in the evolution of protein families. Nat. Rev. Mol. Cell Biol. 10, 709–720 (2009).

29 Piovesan, D., Monzon, A. M. & Tosatto, S. C. Intrinsic protein disorder and conditional folding in AlphaFoldDB. Protein Sci. 31, e4466 (2022).

30 Terwilliger, T. C. et al. AlphaFold predictions are valuable hypotheses and accelerate but do not replace experimental structure determination. Nat. Methods 21, 110–116 (2024).

31 Varadi, M. et al. AlphaFold Protein Structure Database in 2024: providing structure coverage for over 214 million protein sequences. Nucleic Acids Res. 52, D368–D375 (2024).

32 Zhang, C., Shine, M., Pyle, A. M. & Zhang, Y. US-align: universal structure alignments of proteins, nucleic acids, and macromolecular complexes. Nat. Methods 19, 1109–1115 (2022).

33 Mirdita, M. et al. ColabFold: making protein folding accessible to all. Nat. Methods 19, 679–682 (2022).

34 Cameron, A. C. & Trivedi, P. K. Econometric models based on count data. Comparisons and applications of some estimators and tests. J. Appl. Econ. 1, 29–53 (1986).

35 Cock, P. J. A. et al. Biopython: freely available Python tools for computational molecular biology and bioinformatics. Bioinformatics 25, 1422–1423, doi:10.1093/bioinformatics/btp163 (2009).

36 Shannon, P. et al. Cytoscape: a software environment for integrated models of biomolecular interaction networks. Genome Res. 13, 2498–2504 (2003).

37 Durairaj, J., Akdel, M., de Ridder, D. & van Dijk, A. D. J. Geometricus represents protein structures as shape-mers derived from moment invariants. Bioinformatics 36, i718–i725 (2020).

38 Koehler Leman, J., et al. Sequence-structure-function relationships in the microbial protein universe. Nat. Commun. 14, 2351 (2023).

39 Szczerbiak, P. et al. Large protein databases reveal structural complementarity and functional locality. Nat. Commun. 16, 7925 (2025).

40 Buchfink, B., Reuter, K. & Drost, H.-G. Sensitive protein alignments at tree-of-life scale using DIAMOND. Nat. Methods 18, 366–368 (2021).

41 Engel, S. R. et al. Saccharomyces Genome Database: advances in genome annotation, expanded biochemical pathways, and other key enhancements. Genetics 229, iyae185 (2025).

42 Caudal, É. et al. Pan-transcriptome reveals a large accessory genome contribution to gene expression variation in yeast. Nat. Genet. 56, 1278–1287 (2024).

43 Christiano, R., Nagaraj, N., Fröhlich, F. & Walther, T. C. Global proteome turnover analyses of the yeasts S. cerevisiae and S. pombe. Cell Rep. 9, 1959–1965 (2014).

44 Guzman, U. H. et al. Loss of N-terminal acetyltransferase A activity induces thermally unstable ribosomal proteins and increases their turnover in Saccharomyces cerevisiae. Nat. Commun. 14, 4517 (2023).

45 Shrake, A. & Rupley, J. A. Environment and exposure to solvent of protein atoms. Lysozyme and insulin. J. Mol. Biol. 79, 351–371 (1973).

46 Tien, M. Z., Meyer, A. G., Sydykova, D. K., Spielman, S. J. & Wilke, C. O. Maximum allowed solvent accessibilites of residues in proteins. PLoS One 8, e80635 (2013).

47 Cid, H., Bunster, M., Canales, M. & Gazitúa, F. Hydrophobicity and structural classes in proteins. Protein Eng. 5, 373–375 (1992).

48 Chen, Y. & Nielsen, J. Yeast has evolved to minimize protein resource cost for synthesizing amino acids. Proc. Natl. Acad. Sci. U.S.A. 119, e2114622119 (2022).

49 Kabsch, W. & Sander, C. Dictionary of protein secondary structure: pattern recognition of hydrogen-bonded and geometrical features. Biopolymers 22, 2577–2637, doi:10.1002/bip.360221211 (1983).

50 Wootton, J. C. & Federhen, S. Statistics of local complexity in amino acid sequences and sequence databases. Comput. Chem. 17, 149–163 (1993).

51 Mészáros, B., Erdős, G. & Dosztányi, Z. IUPred2A: context-dependent prediction of protein disorder as a function of redox state and protein binding. Nucleic Acids Res. 46, W329–W337 (2018).

52 Hallgren, J. et al. DeepTMHMM predicts alpha and beta transmembrane proteins using deep neural networks. Preprint at 10.1101/2022.04.08.487609 (2022).

53 Paszke, A. et al. PyTorch: An Imperative Style, High-Performance Deep Learning Library. In Advances in Neural Information Processing Systems 32, 8024–8035 (Curran Associates, Inc., 2019).

54 Kanehisa, M., Furumichi, M., Tanabe, M., Sato, Y. & Morishima, K. KEGG: new perspectives on genomes, pathways, diseases and drugs. Nucleic Acids Res. 45, D353–D361 (2017).

55 Cameron, A. C. & Miller, D. L. A practitioner’s guide to cluster-robust inference. J. Hum. Resour. 50, 317–372, doi:10.3368/jhr.50.2.317 (2015).

56 Sherman, B. T. et al. DAVID: a web server for functional enrichment analysis and functional annotation of gene lists (2021 update). Nucleic Acids Res. 50, W216–W221 (2022).

57 Teixeira, M. C. et al. YEASTRACT+: a portal for the exploitation of global transcription regulation and metabolic model data in yeast biotechnology and pathogenesis. Nucleic Acids Res. 51, D785–D791 (2023).

58 Ovek Baydar, D., et al. JASPAR 2026: expansion of transcription factor binding profiles and integration of deep learning models. Nucleic Acids Res. 54, D184–D193 (2026).

59 Blum, M. et al. InterPro: the protein sequence classification resource in 2025. Nucleic Acids Res. 53, D444–D456 (2025).

60 Zhang, G.-C. et al. Construction of a quadruple auxotrophic mutant of an industrial polyploid Saccharomyces cerevisiae strain by using RNA-guided Cas9 nuclease. Appl. Environ. Microbiol. 80, 7694–7701 (2014).

61 Zeng, D.-W. et al. Establishment of succinic acid production in recombinant Kluyveromyces marxianus enhanced by AI-guided enzyme specificity engineering and redox-controlled fermentation optimization. Chem. Eng. J. 523, 168210, doi:10.1016/j.cej.2025.168210 (2025).

62 Liu, J. et al. Efficient production of isomaltulose using engineered Yarrowia lipolytica strain facilitated by non-yeast signal peptide-mediated cell surface display. J. Sci. Food Agric. 104, 5999–6007 (2024).

63 Antunes, D. F., de Souza Junior, C. G. & de Morais Junior, M. A. A simple and rapid method for lithium acetate-mediated transformation of Kluyveromyces marxianus cells. World J. Microbiol. Biotechnol. 16, 653–654 (2000).

64 Tan, L. et al. System metabolic engineering modification of Saccharomyces cerevisiae to increase SAM production. Bioresour. Bioprocess. 12, 19 (2025).

65 Xu, S. et al. Concomitant production of erythritol and β-carotene by engineered Yarrowia lipolytica. J. Agric. Food Chem. 71, 11567–11578 (2023).

66 van der Hoek, S. A. et al. Engineering precursor supply for the high-level production of ergothioneine in Saccharomyces cerevisiae. Metab. Eng. 70, 129–142 (2022).

67 Paradis, E. & Schliep, K. ape 5.0: an environment for modern phylogenetics and evolutionary analyses in R. Bioinformatics 35, 526–528 (2019).

68 Yu, G., Smith, D. K., Zhu, H., Guan, Y. & Lam, T. T.-Y. ggtree: an R package for visualization and annotation of phylogenetic trees with their covariates and other associated data. Methods Ecol. Evol. 8, 28–36, doi:10.1111/2041-210X.12628 (2017).

69 Xu, S. et al. ggtreeExtra: compact visualization of richly annotated phylogenetic data. Mol. Biol. Evol. 38, 4039–4042 (2021).

70 Meng, E. C. et al. UCSF ChimeraX: Tools for structure building and analysis. Protein Sci. 32, e4792 (2023).

